# A developmental transcriptomic atlas of a paper wasp reveals when, where, and in which sex odorant receptors are expressed

**DOI:** 10.64898/2026.12.16.774538

**Authors:** Ronald D. Brown, Colby B. Behrens, Andrew W. Legan, Michael J Sheehan

**Affiliations:** Laboratory for Animal Social Evolution and Recognition Department of Neurobiology and Behavior Cornell University, Ithaca NY, 14853

**Author notes:** equal contribution (Ronald D. Brown, Colby B. Behrens).

## Abstract

Paper wasps are models for social behavior, communication, and cognition, but the temporal and spatial dynamics of their gene expression are largely undescribed. Here, we leverage a developmental transcriptomic atlas of *Polistes fuscatus*, spanning first-instar larvae to adult gynes and males across multiple body segments, to explore patterns of gene expression across development. Genes annotated only as uncharacterized proteins were more tissue- and stage-specific than annotated genes and were over-represented among genes upregulated during metamorphosis, indicating that functional annotation is least complete for this developmental period. As a contrast to uncharacterized genes discovered through automated annotation, we examined when, where, and in which sex the manually-annotated odorant receptor is expressed. Given the importance of this gene family for mediating many behaviors in social insects, substantial work has focused on OR evolution and less on its expression patterns. Larvae expressed few ORs, suggesting limited olfactory capabilities. Most ORs and the co-receptor *Orco* sharply increase expression just before the pupal molt. OR expression was primarily restricted to the antenna, but a small set of ORs was expressed broadly stages and tissues despite minimal non-antennal *Orco* expression. Broadly expressed ORs exhibited lower synonymous and non-synonymous substitution rates than antenna-restricted ORs, despite similar dN/dS, suggesting reduced sequence divergence without comparable shifts in selection. Unlike ants and social bees, paper wasps showed little sex bias in OR expression, including in the 9-exon subfamily implicated in cuticular hydrocarbon detection, consistent with the extended social lives of *Polistes* males. A general-purpose atlas can thus delimit sensory capacities and generate hypotheses about gene function in a non-model social insect.

## Introduction

While some genes are ubiquitously expressed across tissues and cell-types within an animal, the expression of many genes is delimited to specific tissues or developmental phases [1]. Understanding when and where genes are expressed is critical for developing and testing hypotheses about gene function. The developmental expression atlases and datasets of well-studied model organisms are valuable resources for understanding potential gene function. For example, the microarray, bulk RNAseq and now single cell sequencing data for *Drosophila melanogaster* have provided an easily accessible reference for where and when genes are expressed from embryo through many diverse adult tissues [2–5]. From these data, studies have shown that genes that are more broadly expressed across development or in a wider range of tissues tend to show reduced evolutionary rates, likely due to pleiotropic constraints [6,7]. Such resources also allow researchers working on flies and other insects to quickly assess candidate genes from forward genetic screens and interrogate potential functions of genes identified by transcriptomic or selection analyses. Increasingly, genomic and transcriptomic studies make use of non-model species of interest to ecological, evolutionary, and organismal research communities [8–10], though similar expression atlases are lacking for many groups. This is especially true among social Hymenoptera, which have life histories, tissues, and behaviors that differ notably from flies. Research on social insect development has primarily focused on adult caste differences [11–15], with less information about the timing or breadth of expression (but see [16–19]). Given that a sizable portion of genes in non-model insects are annotated as ‘unknown function’, datasets documenting when and where genes are expressed can provide useful insights.

Transcriptional atlases are also useful because patterns of gene expression can reveal insights about behavior, especially in relation to sensory capabilities. The links between behavior and gene expression are often indirect [20,21], but in the case of receptor genes that mediate sensory capabilities the links are relatively more straightforward [22–24]. This fact has been leveraged by broad comparative genomic analyses of receptor family evolution across diverse sensory systems and taxonomic groups [25–30]. In comparison to expansion, contraction, or directional selection of receptor repertoires, when and where receptors are expressed has received less attention across diverse organisms. While expression of a receptor does not in itself demonstrate the use or function of a particular gene, a lack of receptor expression precludes its use.

One focus of genomic studies of social insects has been the evolution and diversification of the odorant receptor (OR) gene family [25–27,31,32]. Many behaviors in social insects are mediated by olfaction, such as nestmate recognition. Recent comparative analyses of OR gene families in Hymenoptera indicate that a large and expanded OR gene family relative to other insects most likely predated the evolution of sociality, but that ants have further expanded their gene families [31]. The 9-exon ORs subfamily is notable for its dynamic pattern of evolution and unusual patterns of receptor expression [25,33]. The 9-exon subfamily has been proposed to mediate cuticular hydrocarbon detection and thus may play a key role in recognition and behavior in social insects [34]. In ants and social bees, 9-exon receptors show biased female-biased expression [33,35,36], further supporting a link with complex social behavior. The developmental timing of gene expression of *Orco*, the odorant receptor co-receptor, and individual OR genes in the clonal raider ant rises early in pupation compared to the late-pupal onset seen in flies [37]. Despite the intense interest in OR function and evolution in social insects, little work has examined patterns of expression broadly over development or across adult tissues. As a result, the links between OR evolution and gene expression remain poorly understood in social insects.

Paper wasps offer a useful comparison to ants and bees for many social and genomic questions. Relative to ants and bees, paper wasps represent an independent origin of sociality [38]. In temperate species such as *P. fuscatus*, colonies are founded by one or a few reproductive females, who rear a first brood of workers [39,40]. Larvae develop within a single cell of the paper nest and are fed by adults [41], suggesting their chemosensory requirements may be limited. As in other social insects, nestmate recognition is mediated by cuticular hydrocarbons [42], and males have limited roles within the nest [38,43,44]. Unlike males of many ants and bees, however, *Polistes* males live off the nest for one to two months during the mating season, forage for themselves, and interact socially at leks [45–47]. Whether paper wasps share the female-biased OR expression seen in other social insects is therefore an open question.

Here we present a general developmental transcriptomic atlas of *P. fuscatus* spanning first-instar larvae to adult gynes (future reproductive females) and males, with increasing segmental specificity over development. Paper wasps have reasonably extended pre-pupal and pupal phases so those developmental stages are well-represented in the atlas. We first describe genome-wide patterns of expression, including when and where genes of unknown function are expressed. We then use the atlas to examine patterns of expression of the OR gene family, which has been manually-annotated in *Polistes* [25]. We examine (i) when ORs and *Orco* are expressed during development relative to other sensory receptor families, (ii) whether the minority of ORs expressed outside the antenna differ from antenna-restricted ORs in their rates of molecular evolution, and (iii) whether OR expression differs between males and gynes, as it does between the sexes in ants and bees. The atlas was designed as a general-purpose resource rather than to target olfaction, though the results demonstrate clear patterns and suggest future hypotheses for research on OR gene family evolution in paper wasps and social insects more broadly.

## Methods

### Insect Collection and Developmental Staging

*P. fuscatus* nests and adults were collected from the wild in the vicinity of Ithaca, New York in June 2019. Nests were flash frozen on dry ice in the middle of day. Developmental stages of larvae and pupae removed from frozen nests were identified based on morphology [48]. Larval samples were collected from open cells, while pupal samples were extracted from under their pupal caps. First instar larvae were identified by their extremely small size. Third instar larvae based on their size (≈0.5cm) and round shape as compared to later instars. Fifth instar larvae bore elongated bodies (≥1cm) and larger head capsules. Prepupal stages were removed from under the pupal cap. Pre- and post-meconium prepupae were differentiated based on the characteristic lighter color, translucent dermis, stiffer appearance, and nascent eye development visible of the latter. Subsequent post-molt pupal stages were divided into five stages, of which three are represented in this dataset, delineated by the extent of darkened, melanized pigmentation, which develops gradually over the 2-3 week pupal period in *Polsites*. Pupal stage 1 exhibited no melanized pigmentation. Pupal stage 3 (8-12 days later) bore eye pigmentation and melanization over 50% of the thorax, and pupal stage 5 showed adult pigmentation characteristic of individuals immediately prior to eclosion (Fig. 1A). Adults were collected separately in the fall of 2019 while foraging on flowers. Larval samples beyond instar 1 and prepupal samples were divided between head and body tissues, posterior of the head capsule, and first annulation. Pupal and adult wasps were divided into head, thorax, and abdomen at the anterior pronotum and petiole. Abdominal samples from P1 samples were of low quality and were dropped from this study.

**Figure 1.**
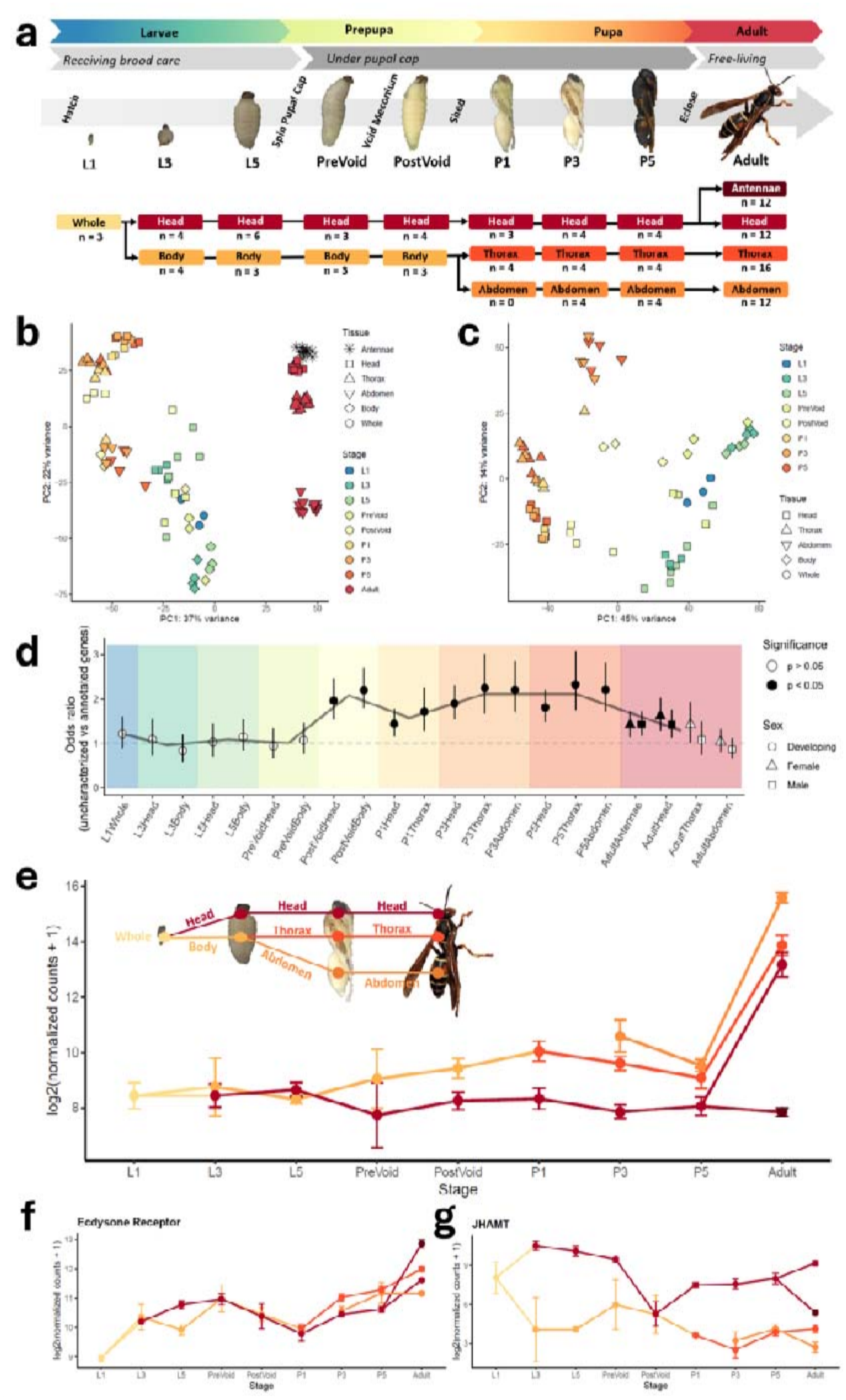
A transcriptomic atlas of paper wasp development. **a.** Schematic of individual development and sampling regime. Eggs in a nest cell hatch and develop through five larval instars (L1 – L5) over 2 weeks before closing the cell by spinning a pupal cap. After voiding their meconium and shedding, they continue through pupation, which we had divided into 5 stages (P1-5), over 2-3 weeks before eclosing as adults. RNA was isolated from first, third and fifth instar larvae, prepupae prior to and following releasing meconium, three pupal stages, and adults. RNA of L1 larvae were taken from the whole organism and subsequent larval and prepupal stages were separated into head and body at the head capsule. Pupal and adult stages were divided into head, thorax and abdomen. Additional antennae were also collected for adults. **b.** Samples clustered according to stage and tissue, with PC1 cleanly separating juvenile and adult samples. **c.** PCA of juvenile samples only, with adults omitted to highlight relationships among developing tissues. **d.** Expression of uncharacterized proteins is enriched throughout pupal stages and tissues. Odds ratios indicate the likelihood of uncharacterized genes being enriched in a stage and tissue compared to annotated genes, with values greater than 1 indicating overrepresentation. Filled shapes represent significantly enriched groups as assessed by Fisher’s exact tests with Benjamini-Hochberg correction. Error bars indicate 95% confidence intervals for each group. The major line follows the mean odds ratio for each developmental stage. **e-g.** Transcriptional dynamics of key insect developmental genes. Each point represents the mean normalized transcript counts for a stage and tissue with standard error bars.

Samples were stored at −80°C, homogenized in RLT by VWR Mini Bead Mill Homogenizer, and spun down to separate cuticle and residual lipid that could clog extraction columns. The RNA was extracted using Qiagen RNeasy Mini Kit (QIAGEN #74106) following manufactures instructions and quantified by Thermo Scientific NanoDrop Spectrophotometer. Libraries were prepared using the NEBNext Ultra II RNA Library Prep Kit for Illumina (NEB #E7770L). Libraries were analyzed on a fragment analyzer for quality control and sequenced by Novogene on an Illumina HiSeq (Illumina, San Diego, CA, USA).

### Gene Expression Quantification

Paired-end reads were processed with fastp v1.3.3 and mapped to the *P. fuscatus* genome (CU_Pfus_HIC [49]) available through NCBI (NCBI:txid30207) using STAR v2.7.11b [50]. We used a genome annotation file that reports updated IsoSeq-informed gene models [51], and further updated the annotation by replacing automated annotations of odorant receptors with manually-curated annotations of *Polistes* receptors [25]. The annotation used in this work is provided as a supplemental file. Reads per gene were then counted with HTSeq-count [52].

All analyses were performed in R Version 4.5.0 [53]. The raw count matrix was filtered to remove genes with fewer than 10 reads across the dataset, resulting in 12,978 retained genes across the transcriptome. Counts were then variance-stabilizing transformed using the vst() function from DESeq2 v1.48.1 [54]. These gene counts were used in subsequent principal component, differential expression, and other exploratory analyses. Clustering and heatmaps were performed and generated using the R package pheatmap v1.0.13.

### Expression specificity across the developmental transcriptome

Though well-annotated for a non-model species, the *P. fuscatus* annotation describes 2,056 “uncharacterized” protein-coding genes that lack functional information. Describing the expression dynamics of these genes could provide insights into their functions, so we examined their patterns of expression via two measures of expression breadth: specificity and enrichment. Expression specificity was quantified with the standard tissue specificity index tau, which indicates how restricted a gene’s expression is across biological groups [1]. Tau was computed as: τ = Σ(1 − x_i_/x_max_)/(n − 1), where x_i_ represents expression in a condition, x_max_ represents the maximum expression across all conditions, and n represents the number of conditions tested.

Tau values range from 0 to 1, with 1 indicating expression is confined to a single group and 0 indicating uniform expression across all conditions. We also characterized if expression of a gene was enriched in a specific tissue and stage. A gene was considered enriched when the mean group expression was at least 5 counts per million (CPM) and when the log2(CPM+1) expression of the group was 2 units higher, representing a 4-fold difference, than the average expression of all other groups. After identifying enriched genes in each sample group, we tested for enrichment of uncharacterized genes compared to annotated protein-coding genes.

Significance of enrichment was tested via Fisher’s exact tests, and odds ratios were calculated to quantify the magnitude and direction of enrichment. Odds ratios above 1 indicated overrepresentation of uncharacterized genes within a group’s enriched gene sets.

### Expression breadth of odorant receptors

In *P. fuscatus*, 231 odorant receptor genes were previously manually-annotated [25] and the resulting gene models were incorporated into the annotation used in this study. These receptors belong to 25 named subfamilies, including the large “9-exon” subfamily and the OR co-receptor *Orco*. Given the diversity of subfamilies, subfamily identity was incorporated into all subsequent OR analyses.

Though OR genes are typically expressed in olfactory tissues like antennae, some odorant receptors were expressed across a myriad of tissues and stages. We therefore quantified the breadth of expression of each OR with two metrics: detection and specificity. Genes were “detected” in a group when the mean CPM ≥ 1 and when at least half the samples (minimum 2) expressed ≥ 0.5 CPM. We also quantified the standard tissue specificity index tau, as described above, with minor changes. Odorant receptors are known to be highly expressed in antennae and head samples, which may include matured or developing antennae. To avoid biasing our metrics due to antennal signal and to estimate specificity across broader tissue classes, we calculated specificity of OR genes across 13 sample groups that contained no head tissue. We defined OR genes as broadly expressed when they were expressed in the majority of tissues and stages and when τ < 0.75.

### *Orco*-constrained expression

To assess the extent to which OR chemosensory function may be constrained or facilitated by *Orco* expression, we summed the normalized counts of all OR genes for each tissue and stage combination. Adult antennae house canonical olfactory receptor complexes, so we established the ratio of OR:*Orco* expression in antennae (∼4.6 OR/*Orco* transcripts) as a reference to estimate the amount of OR expression that could be associated with *Orco* in other tissues to form functional chemoreceptors. Using this ratio, we estimated OR expression capacity for all other tissue and stage combinations in the atlas relative to *Orco*.

### Development of sensory receptor expression

In addition to odorant receptors, we examined the developmental patterns of other sensory pathways. This included 3 visual (opsin), 8 gustatory, and 11 ionotropic genes. Genes from other pathways were retrieved from NCBI annotations and were not manually reannotated like odorant receptors. To track their expression across development, we extracted normalized counts of receptors across head samples, calculated the mean expression from each stage, and contrasted those values with the mean expression from the first developmental timepoint, first-instar larvae (L1). Positive values indicate increased expression compared to L1 larvae while negative values indicate decreased expression. Calculations were performed separately for each gene, but for visualization purposes we also calculated the mean expression change of each receptor group at each stage.

### OR expression breadth and rates of molecular evolution

To examine how rates of molecular evolution are associated with expression specificity, we calculated rates of OR evolution within *Polistes* species. Previously identified *Polistes* orthogroups [25] were filtered to retain genes with single-copy orthologs across five *Polistes* species. We then estimated values of pairwise dN, dS, and dN/dS between *Polistes fuscatus* and *Polistes dominula* using the yn00 method in PAML v4.9 [55], resulting in estimates for 96 OR genes. To determine if genomic organization was associated with expression breadth, we examined OR distribution across tandem arrays, with arrays defined by a minimum 5 kb gap according to annotation coordinates. Wilcoxon rank-sum tests were used to assess if rates of molecular evolution (dS, dN, dN/dS) differed across expression classes. Larger models incorporating array size, OR subfamily, and antennal expression yielded similar results.

### Analysis of sex-biased expression in adult wasps

To identify genes with sex-biased expression, we used DESeq2 to perform pairwise contrasts between sexes for each adult tissue. For each tissue, we retained genes with at least 10 reads in 3 or more samples, resulting in 10,190 genes in antennae, 10,645 genes in the head, 10,198 genes in the thorax, and 10,535 genes in abdomen samples. Significance was called at FDR < 0.05. To contrast differential expression patterns between odorant receptors and the broader genome, we calculated the proportion of differentially-expressed genes among all detected genes, the proportion of differentially-expressed OR genes among detected Ors, and the proportion of differentially-expressed OR genes relative to all annotated ORs. These were performed separately for each tissue.

### Phylogenetic reconstruction of Hymenopteran odorant receptors

To examine patterns of odorant receptor expansion and sex-biased antennal expression across Hymenoptera, we first constructed phylogenetic trees of the 9-exon and L OR subfamilies. Protein sequences from wasps (*Polistes fuscatus*), bees (*Apis florea*), and ants (*Camponotus floridanus*, *Harpegnathos saltator*) were used in the final analysis. Odorant receptor gene and pseudogene models encoding proteins with lengths less than 350 amino acids were excluded from phylogenetic reconstruction. Protein sequences were aligned using MAFFT (Katoh and Standley 2013) version 7.453 with options “--genafpair” and “--maxiterate 1000” (strategy E-INS-i). The alignment was trimmed using trimAl with option “-gappyout” to remove gap rich columns, generating a phylip alignment of 203 sequences with length 334 amino acids [56]. Phylogenetic trees of both subfamilies were constructed with RAxML version 8.2.12 and no specified outgroup. The trees were visualized in R using the ggtree package.

To compare sexually dimorphic antennal expression across species, we accessed previously published expression data. Data from the ants *Camponotus floridanus*, *Harpegnathos saltator*, and *Ooceraea biroi* (not included in phylogenetic reconstructions) were accessed from Zhou et al. [57], while data from the honey bee *Apis florea* were accessed from Karpe et al. [36].

Statistical comparisons of subfamily-specific proportions of sexually dimorphic ORs among Hymenopterans were conducted using Fisher’s exact tests. Statistical comparisons of sexually dimorphic transcription of 9-exon and L subfamily ORs (as represented by log2(fold change) values) between *P. fuscatus* and the four other species were conducted using Wilcoxon rank sum tests.

## Results

### 1. A developmental transcriptomic atlas for the paper wasp *Polistes fuscatus*

To explore general transcriptomic patterns across the genome we examined normalized counts from tissues sampled across nine stages of wasp development (Fig 1A). After filtering and quality-control steps, the dataset retained 116 samples spanning the first larval instar to adult males and gynes. The samples cluster by stage and tissue (Fig 1B, S1). PC1 (37%) separates developmental stages, while PC2 (22%) separates tissue types. Because the adult samples were most distinct along PC1, we ran a second PCA with the larval and pupal samples that revealed similar structuring (Fig 1C). This analysis highlights the transitional nature of pre-pupal samples between when the larvae spin their silk cocoon caps on their cells to when they molt into pupae.

In the *P. fuscatus* genome, 15% of the genes are ‘uncharacterized proteins’, meaning that although a gene model is predicted, functional information is not available. These genes are often lowly-expressed, and approximately 20% of the uncharacterized genes never reach 1 read count per million across tissues or life stages compared to 3% of genes with annotations (χ² = 750.26, p < 0.001). The excess of lowly expressed genes may be the result of misannotation or simply expression in tissues or timepoints that are not well sampled in this dataset. To test the breadth of uncharacterized gene expression, we calculated tau (*τ*), a measure of the specificity of gene expression, where a value of 0 represents uniform expression across the dataset and 1 would mean entirely restricted expression to one tissue and stage [1]. Among expressed genes (CPM > 1), those with annotated functions tend to be more broadly expressed across tissues and/or developmental stages (Wilcoxon rank-sum test, p < 0.001; median uncharacterized τ = 0.35, median annotated τ = 0.20). Uncharacterized genes are also almost twice as likely to be highly specific (τ > 0.75, χ² = 78, p < 0.001, 14.4% v. 7.7%) These patterns are robust even when controlling for expression level, suggesting that misannotation of weakly expressed genes cannot solely account for the pattern. Interestingly, uncharacterized genes are enriched in metamorphizing tissues compared to annotated genes, and are enriched in adult antenna and heads (which contain the antenna) of both sexes (Fig 1D).

The expression atlas provides a resource for exploring the expression patterns of individual genes, pathways, or gene families over development. Full raw count matrix, metadata and R scripts have been provided in the supplemental material to facilitate visualizing the expression pattern of any gene in the *P. fuscatus* database by NCBI Gene locus ID number. This tool displays the log of the selected gene’s normalized counts at each stage, with transcriptional trajectories broken up by tissue. As examples, we plot the expression patterns for three key genes (Fig 1E-G), each showing expected patterns of expression: vitellogenin (LOC122522259) is highest in the adult abdomen, the ecdysone receptor (LOC122519931) increases as pupation approaches, and juvenile hormone acid methyltransferase (LOC122522486) declines over the larval period while increasing again in adults.

### 2. Timing of Gene Expression Varies among Sensory Systems

Given the importance and interest in chemosensation in social insects, we used the atlas to interrogate the expression timing and locations of the OR gene family and compared it to other chemosensory and visual system genes. Consistent with work in other insects, the transcriptomic atlas suggests that paper wasp larvae have limited odorant receptor detection capabilities. Only 30 of the 231 annotated OR genes are detectably expressed in at least one larval sample (Fig 2A). Most ORs show limited expression outside the adult antenna (or head samples that contain antenna as well), though 13 OR genes are broadly expressed, some at appreciable levels in every sample (Fig 2B). The transcriptomic data here cannot definitively test whether larval or non-antennal OR expression is associated with chemosensory abilities, but the data suggest that most non-antennal expression may have little to no chemosensory function. In the antenna, the total OR expression is 4.58 times the level of expression of the co-receptor *Orco*. If we assume a similar OR-*Orco* expression ratio would be needed for chemosensation in other tissues, we can estimate whether there is sufficient *Orco* expression in the other tissues.

**Figure 2.**
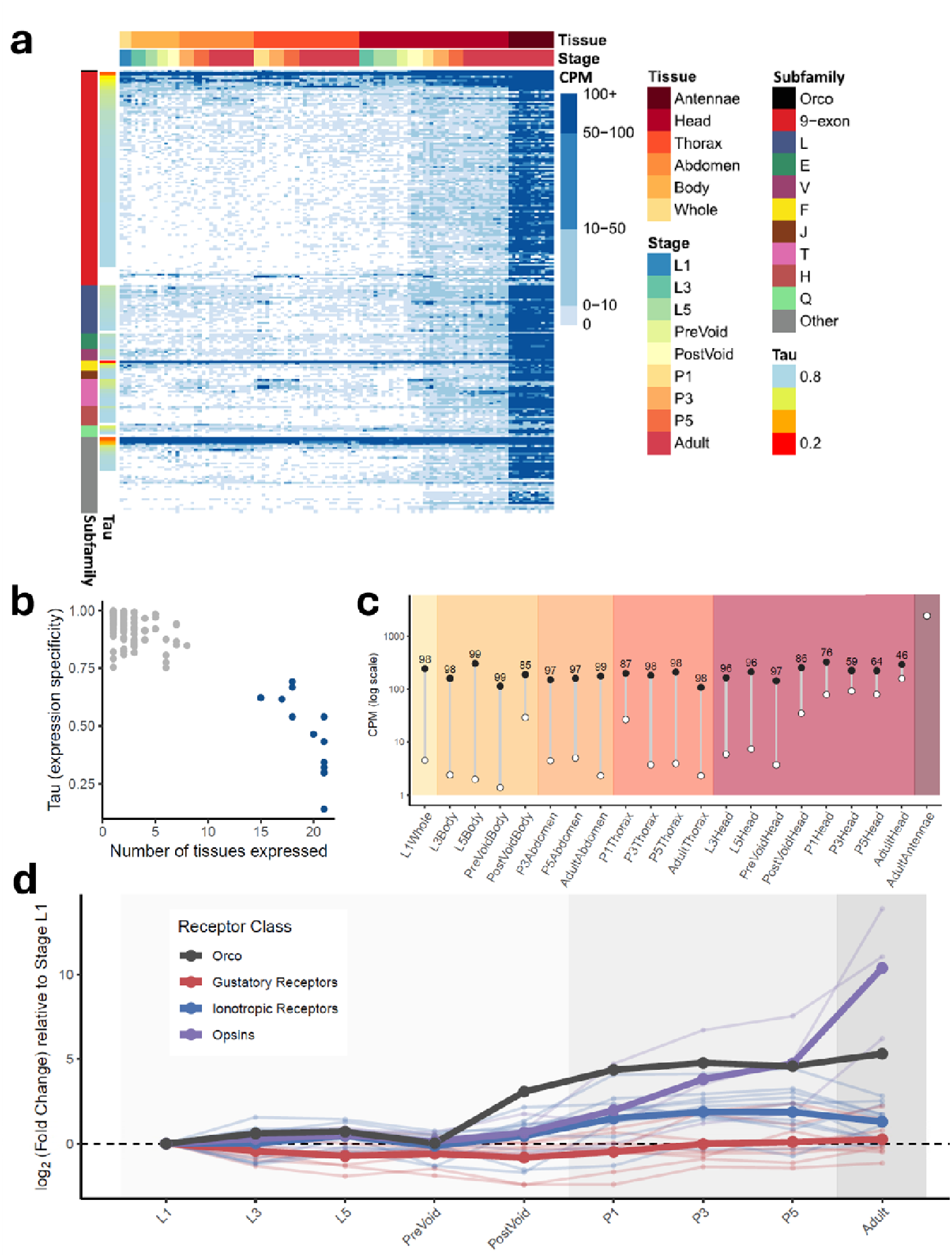
Odorant receptor expression is activated during early development. **a.** Odorant receptors experience a marked increase in expression following larval post-void meconium shedding. The heatmap displays normalized expression (counts per million) of OR genes across stages and tissues. Genes are organized by odorant receptor subfamilies. Within subfamilies, genes are sorted according to tau, a tissue specificity index where low values indicate broad expression across tissues and stages. **b.** Broadly-expressed OR genes exhibit lower tissue specificity (tau), and a subset of OR genes exhibit broad expression across the atlas (blue points). Each point represents a single OR gene. **c.** Early development olfactory abilities are likely constrained by expression of the co-receptor *Orco*. Black circles indicate summed expression of all OR genes, excluding *Orco*. White circles indicate the effective OR expression capacity predicted from local *Orco* expression (Orco CPM x antennal OR:*Orco* ratio). Samples are grouped by tissue. **d.** Odorant receptor transcriptional programs (visualized with *Orco*) activate earlier in development than ionotropic and photosensitive programs, while gustatory receptor expression is generally consistent throughout development. Only head samples are plotted, with the exception of whole body L1 larvae. Minor lines represent individual genes. Major lines represent mean expression for each receptor class. Values are plotted relative to stage 1 larval samples.

The data show that the summed OR expression greatly exceeds the expected capacity of ORs that *Orco* could bind with (Fig 2C). The disparity is only reduced and approaches adult capacity in pupal heads as the adult olfactory system develops.

The timing of *Orco* expression shows a notable increase prior to pupation in the last pre-pupal stage we measured (Fig 2D). Wasps that had spun their silk cap but not yet shed their meconium (pre-void) showed minor *Orco* expression that was essentially indistinguishable from early larval stages, but after voiding their meconium but prior to molting into the pupal form (post-void) we observed substantial increases in *Orco* expression. Subsequent pupal and adult stages showed slight increases relative to the post-void stage. The timing of *Orco* expression is not reflective of a general pattern of sensory system development, but rather appears specific to the olfactory systems. Like *Orco*, we see increased expression of nearly all ORs in the same post-void stage (Fig 2A). Other chemosensory gene families show different patterns. Gustatory receptors have relatively constant expression rates across timepoints while ionotropic receptors delay their increase until after the pupal molt (Fig 2D). Visual opsins also start showing increased rates of expression after the pupal molt, suggesting that the cellular machinery involved in these processes are being manufactured at this time.

### 3. Expression Breadth of OR Genes is Associated with Rates of Molecular Evolution

The observation of a subset of broadly expressed ORs in the atlas (Fig 2B) led us to investigate if expression breadth is related to subfamily membership, genomic location, or rates of molecular evolution. Of the broadly expressed ORs, 4 belong to OR subfamilies with a single member in paper wasps while 7 are 9-exon subfamily receptors (Fig 3A). Three of the individual subfamily members (C, D, W) are all found in different genomic locations rather than part of an array, suggesting that multiple distinct gene regulatory sequences have evolved to generate broad expression. The 7 broadly-expressed 9-exon receptors reside across three genomic locations. One is a singleton, one belongs to a large array of 50+ genes, and 5 belong to a single array (Fig 3B). The similar broad regulation of a group of tandemly arrayed 9-exon receptors suggests that they either have a single shared regulatory architecture or that the gene duplications that lead to the array may have included a broad regulatory element that has been retained across the genes.

**Figure 3.**
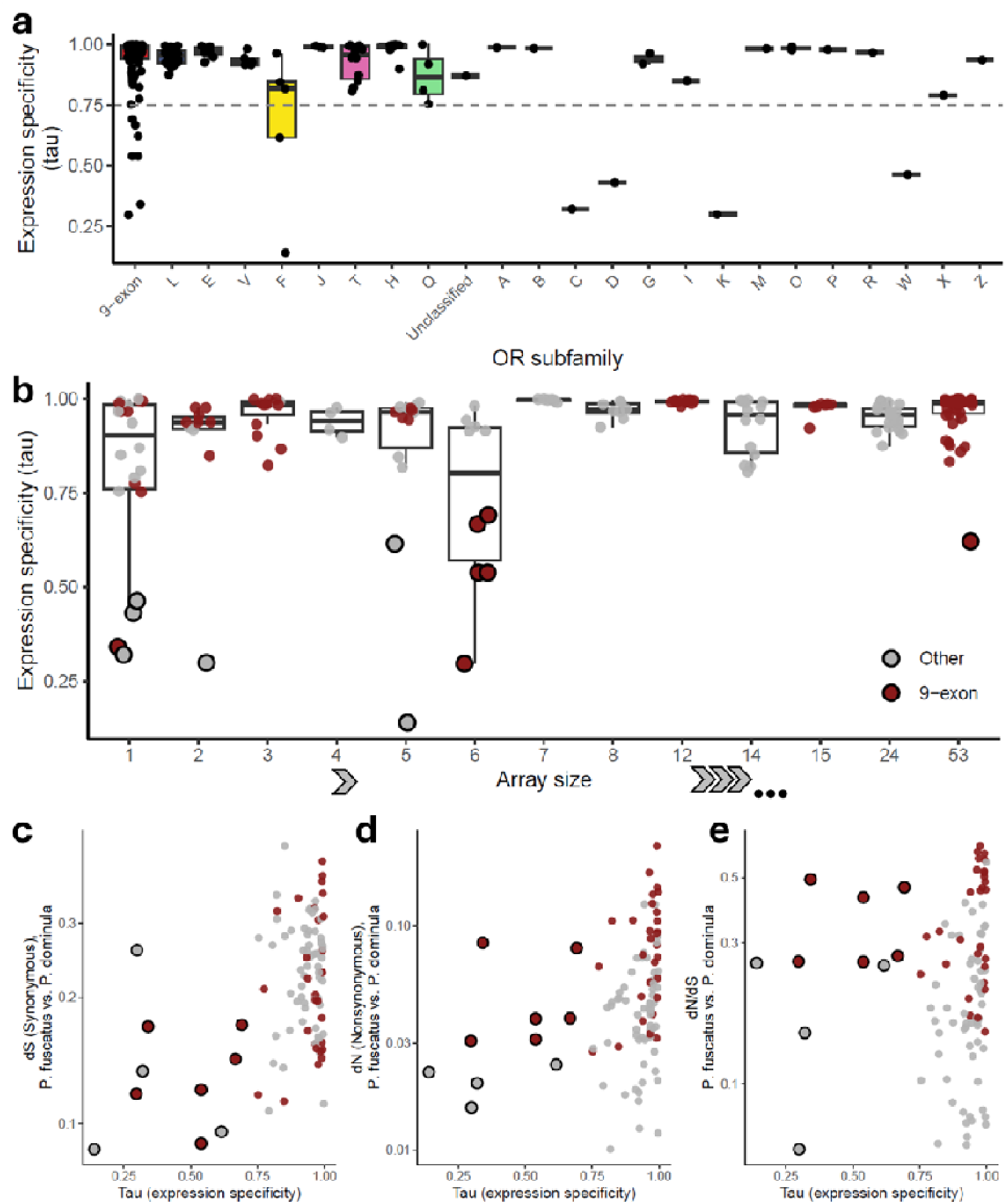
Broadly expressed odorant receptors experience slower rates of evolution. **a.** Expression specificity varies across OR subfamilies, and 9-exon and single-member subfamilies have significant representation among broadly-expressed ORs. The dashed line indicates the specificity cutoff for broad expression, and larger points denote broadly-expressed OR genes. **b.** Broadly-expressed genes are distributed a myriad of array sizes. ADD Array definition. Points are colored by membership to the large 9-exon subfamily. **c-e.** Broadly expressed genes exhibit lower rates of synonymous (c) and nonsynonymous (d) evolution, but similar rates of dN/dS (e) as narrowly-expressed genes. Genes with broad expression are denoted by larger, outlined points.

Breadth of expression correlates with rates of molecular evolution across genome wide surveys in a range of species [7,58], so we next examined if the breadth of OR expression was related to rates of molecular evolution. Among shared single-copy orthologs, broadly expressed genes did not differ from the narrowly expressed group in terms of dN/dS ratio between *P. fuscatus* and the distantly related *P. dominula* (Table 1, Fig 3 C-E). While the dN/dS ratio did not differ, we observed that broadly expressed OR genes had lower dN and lower dS compared to the narrowly expressed group. These patterns are robust when accounting for antennal expression, subfamily, and array size. Given that broadly expressed ORs do not appear to have clear mechanisms for functions as chemoreceptors but are not evolving faster (if anything mutating slower) than the antennal specific ORs it suggests that they may have some functionality, even if it is not as canonical odorant receptors.

**Table 1.** Molecular rates of evolution across broadly and narrowly expressed OR genes. The median synonymous (dS), nonsynonymous (dN), and dN/dS ratios are provided for both gene classes. Statistical significance was assessed by Wilcoxon rank-sum tests.

| **Metric** | **Broad (n=10)** | **Narrow (n=86)** | **P value** |
|---|---|---|---|
| dS | 0.127 | 0.229 | **< 0.001** |
| dN | 0.031 | 0.0469 | **0.046** |
| dN/dS | 0.260 | 0.218 | 0.385 |

### 4. Little Sex Bias in OR Gene Expression in Paper Wasps

Compared to ants and honeybees, which show notable sex biases in expression of OR genes [33,36,57], paper wasps exhibited minimal sex bias in OR gene expression. In adult male and gyne antennal samples, only 20 of the 218 antennal OR genes were differentially expressed between the sexes (Fig 4A, padj < 0.05), with a majority of these genes belonging to the large 9-exon or L subfamilies. More broadly, fewer OR genes exhibited sex-biased expression than the genomic background in the adult antenna, head, and abdomen (Fig 4B, Fisher’s exact tests, padj < 0.05 for all tissues). A similar trend was observed in the thorax, but OR differential expression did not significantly differ from background signal (padj = 0.17), likely due to the relatively small number (n=26) of ORs expressed in this tissue.

**Figure 4.**
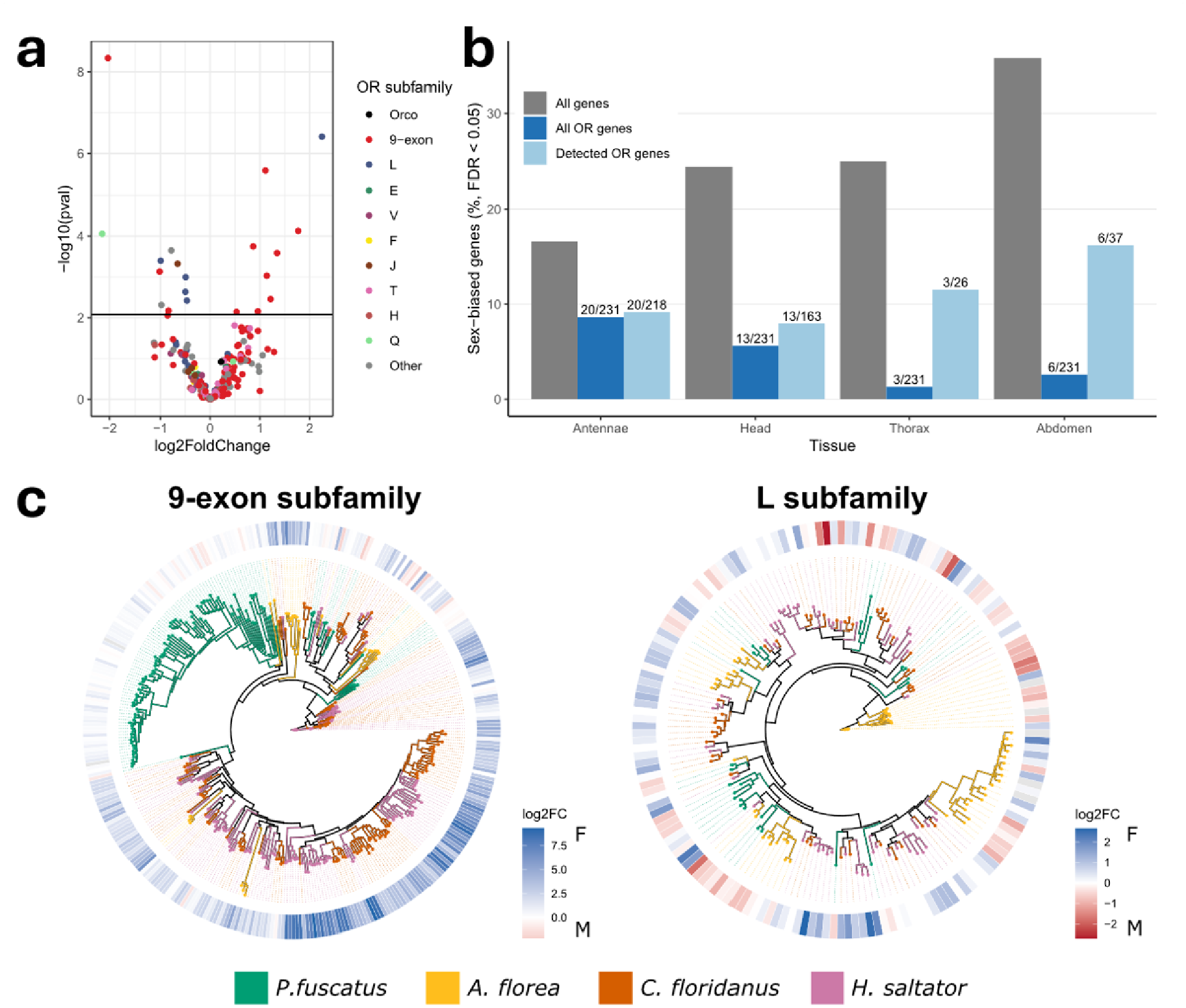
Adult paper wasps exhibit limited sex-specific expression of odorant receptor genes. **a**. Across tissues, hundreds of genes are differentially expressed between sexes, but relatively few OR genes exhibit significant differences. Gray bars indicate the percent of all detected genes that are differentially expressed. Dark blue bars indicate the number of significant OR genes out of the 231 annotated genes, while light blue bars indicate the number of significant OR genes out of those detected in the tissue. **b.** 20 OR genes are differentially expressed in antennal tissue. The volcano plot shows the log2 fold change between sexes, with positive values biased in females and negative values biased in males. Points represent individual genes and are colored according to the OR subfamily. **c.** Phylogenetic reconstruction based on amino acid alignments of the 9-exon subfamily odorant receptors and L subfamily odorant receptors from a honey bee Apis florea (data from Karpe et al. 2016), two ant species (Camponotus floridanus, Harpegnathos saltator; data from Zhou et al. 2012, 2015), and the paper wasp Polistes fuscatus (this study). Sexually dimorphic gene transcription data is mapped onto the trees as log2(fold change) where positive values (blue) are female-biased and negative values (red) are male-biased.

In a honey bee, *Apis florea*, and three ant species, *Camponotus floridanus*, *Harpegnathos saltator*, and *Oocereae biroi*, antennal transcription of 9-exon ORs was found to be highly biased towards females (Fig 4C, S2B) [33,36,57]. However, 9-exon OR transcription was not especially female biased in *P. fuscatus* compared to these species. The proportion of genes in the *P. fuscatus* 9-exon subfamily that showed any male bias (36/109) was substantially greater than in the other four social hymenopterans examined (two-sided Fisher’s exact test; *P* = 5.9e-15; odds ratio = 10.9; Fig S2). Moreover, a larger proportion (21/25) of the *P. fuscatus* L subfamily was male biased than that of the other four species (63/172) (two-sided Fisher’s exact test; *P* = 3.52e-05; odds ratio = 9.0; Fig S2), and fold change values of sexual dimorphism were significantly different between *P. fuscatus* and other social insect species (Wilcoxon rank sum test: *P* = 0.004; W = 2908).

## Discussion

We have presented a developmental transcriptomic atlas that documents broad changes in gene expression across stages and body segments. Developmental atlases of this sort are rare among Hymenoptera and this is the most comprehensive resource for a social vespid.

Understanding the timing and location of gene expression can provide important insights about potential gene function [59,60]. This is important in non-model insects where much of the protein annotation is the result of similarity to named proteins in other species and many proteins are uncharacterized [61,62]. Prior developmental transcriptomic studies in social insects have often sampled whole larvae and pupae, with varying degrees of temporal specificity [16,17,19,63]. In this study, we examined transcription across different segments, providing increased insights into when and where genes are expressed. In the present study, we found that uncharacterized proteins were overrepresented during metamorphosis. These genes may have roles in tissue specification that occurs during the pre-pupal stage or in the maturation of tissue throughout the roughly two-week pupal stage of paper wasps.

Uncharacterized proteins were also enriched in the adult antenna, which was the most precisely dissected tissue in the atlas. Paper wasp antennal transcriptomes may be specifically enriched for uncharacterized genes, but finer-scale dissection of other specific organs could similarly find enrichment of uncharacterized genes. Additionally, the present dataset lacks embryonic stages, which could reveal additional patterns of expression for both characterized and uncharacterized genes.

The wasp atlas is designed to be general-purpose and useful as a starting point for investigation into a range of developmental processes but can nevertheless be used to address specific hypotheses. While some insect larvae are free living and therefore should be expected to have a range of at least somewhat developed sensory capabilities [64–66], social insect larvae live sheltered lives with consistent care from adults. In the case of paper wasps, the entire larval and pupal phases take place in the confines of a narrow cell that limits motion and sensory engagement with the environment. Larvae are not inert and can actively interact with adults in relation to feeding and trophallaxis [67,68], and while it is clear that wasp larvae can detect some stimuli [69], the umwelt of social insect larvae has received very little attention. Of the sensory receptors we investigated, only gustatory receptors showed steady levels of expression throughout development. Arguably the main role of a larva is to feed and grow, so receptors involved in feeding are to be expected, though it is interesting that non-feeding pupal stages show similar levels of expression. The expression of other receptors was much lower in larvae, especially the ORs. The analyses suggest that larval odorant detection may be very limited in terms of both the small number of ORs expressed and the relative lack of *Orco* expression to form functional receptors. For ORs, IRs, and opsins, we saw notable increases in expression during the pupal phases, with the earliest increase seen in the ORs. Prior work in ants has found that *Orco* is necessary for normal antennal lobe development [70,71] and that ORs show increased expression in pupal stages as the antenna develops [37]. In paper wasps, we see a similar pattern. Whether this pattern is shared across other social insects or the aculeate Hymenoptera more broadly will require similar observations in a wider range of taxa.

Most ORs are restricted in their expression, showing clear biases towards the antenna (or head samples that contained the antenna). However, some ORs are broadly expressed across tissues and developmental stages, with some genes being nearly ubiquitously expressed at a moderate level. Across the genome, broadly expressed genes tend to have reduced evolutionary rates, presumably because of the increased potential for pleiotropic interactions in genes that are broadly expressed [6,72]. However, whether broadly expressed OR genes would face similar constraints is less obvious. Expression of *Orco,* the co-receptor necessary to form functional odorant receptor heteromers [73,74], is extremely limited outside the antenna in this dataset such that it would seem likely that most non-antennal OR expression cannot produce functional chemoreceptors. If this is the case, then we might expect broadly expressed receptors to have increased evolutionary rates compared to antennal-restricted receptors since they would seemingly be non-functional. However, we observed the opposite pattern. If anything, broadly expressed OR genes showed reduced dN and dS (though a similar dN/dS ratio), suggesting greater conservation of broadly expressed OR gene sequences consistent with some biological function. But what might their function be? These OR genes may act as canonical ORs in the antenna but have other, non-olfactory functions outside of the antenna. It is also possible that the stoichiometry of OR and *Orco* expression in non-antennal tissue is very different from what is observed in the antenna. From the present data it is unclear if the non-antennal OR expression occurs in internal tissues, such that they might be involved in sensing chemicals in hemolymph, or if they are expressed on the exterior to detect substances in the external world. A prior study examining OR expression in the antenna, heads, legs, and bodies of ants also found a subset of ORs that were expressed outside the antenna in adults [33], so this pattern is not limited to paper wasps. Targeted studies examining where non-antennal ORs are expressed and whether they mediate responses to environmental or internal stimuli will be needed to resolve the questions raised by these analyses.

In social Hymenoptera, females are involved in more complex social interactions than males. In contrast, males usually have a more singular focus on mating. These differences in adult social behaviors appear to correlate with sexually dimorphic transcription of ORs in ants and bees. In ants, 9-exon subfamily ORs are enriched in the antennae of female workers compared to males [33,57]. Indeed, in ants and social bees, the CHC-sensitive basiconic sensilla are completely absent on male antennae [75–79]. On the other hand, CHC-sensitive antennal basiconic sensilla and associated neural architecture in the antennal lobe have been found in hornet males [80,81]. Our observation departs from previously reported patterns of OR transcription in ants and social bees. Most notably, the 9-exon subfamily that shows strongly female-biased expression in honey bees and ants shows markedly less sexual dimorphism in transcription in *Polistes fuscatus*. While a majority of *P. fuscatus* 9-exon ORs (73/109) trend toward female bias, many were male-biased. Moreover, the most male-biased odorant receptor gene was a 9-exon receptor, *PfusOr94*, and in total five 9-exon receptors were significantly male biased compared to gynes. If 9-exon ORs detect social chemical signals in *Polistes*, as has been suggested in ants, then how might *P. fuscatus* males utilize these receptors? Unlike some other social insects, male *P. fuscatus* paper wasps live off the nest for 1-2 months during the fall mating season and actively forage for themselves on flowers. Additionally, *P. fuscatus* males, like males of other *Polistes* species, form aggregations away from the nest where they engage in weeks of social interactions [46,47]. At these aggregations, male paper wasps might rely more on social chemical cues compared to males of other social insect species that do not form prolonged male aggregations. Compared to the drones of honeybees and the males of ants, male paper wasps have much richer and more complex lives away from the nest that seemingly require more similar sensory capabilities to what is seen in females. A recent single cell RNAseq analysis of wasp brains, found that although males had distinct transcriptional profiles, males and gynes had compositionally the most similar brains, even compared to gynes and other females, highlighting the lack of strong sex differences in key neural traits in paper wasps [51]. The similarity in OR expression fits this same pattern.

---

**Supplementary Figure 1.**
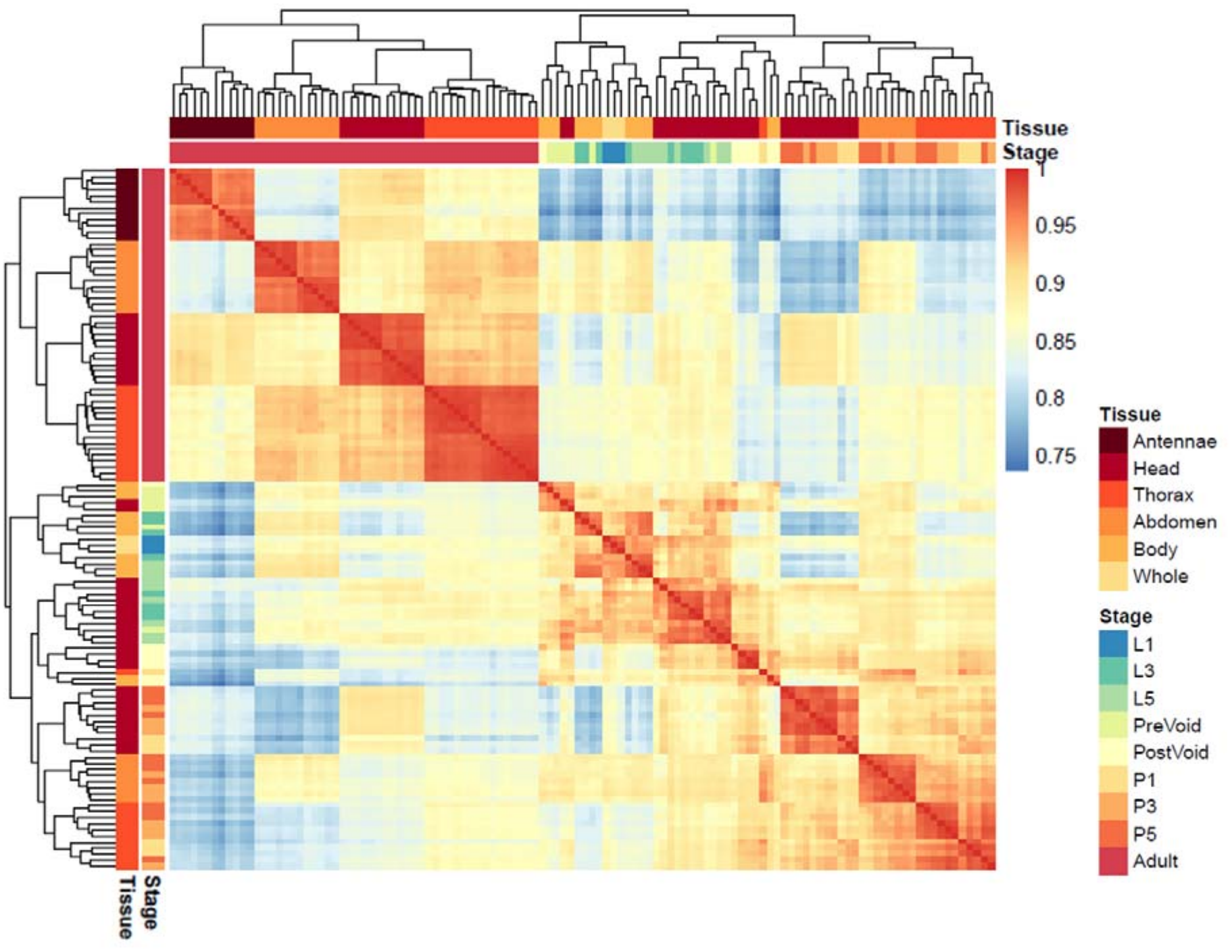
Hierarchical clustering of the developmental transcriptome separates larval, pupal, and adult tissues. Values are colored and clustered according to Pearson correlations of variance-stabilized expression. Annotation bars denote the tissue and stage of samples.

**Supplementary Figure 2.**
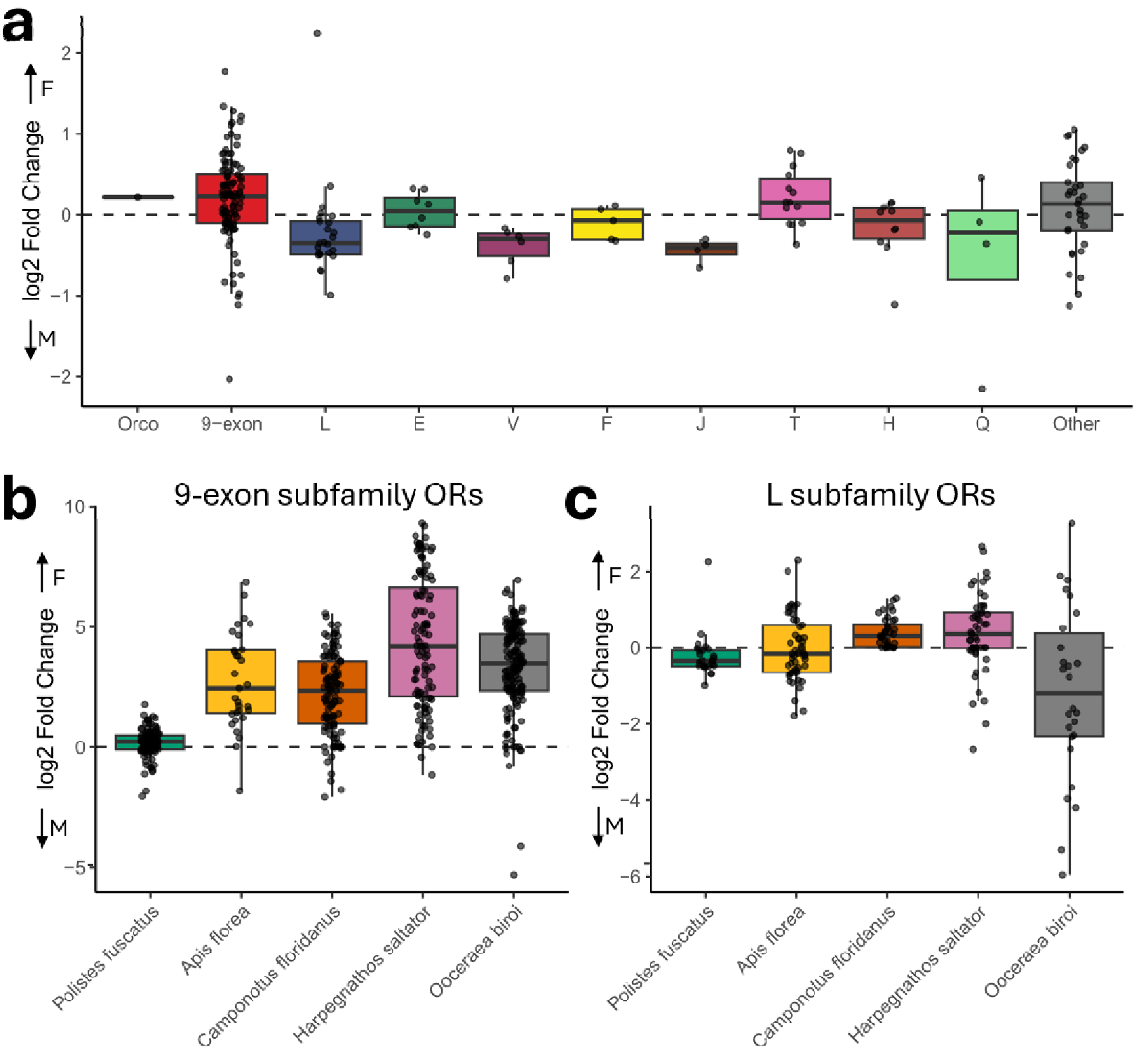
Sexually dimorphic antennal OR expression within Hymenoptera. **a.** Differential expression of genes across OR subfamilies. ORs with positive fold change values were biased towards female antennae, and those with negative fold change values were biased towards male antennae. **b-c.** Differential expression of the 9-exon subfamily (b) and the L subfamily (c) is plotted across Hymenopteran species. The median value is indicated by a solid black line within each box. Box lower and upper edges denote first and third quartiles. Whiskers extend to 1.5 times the inter-quartile range.

## References

1. Yanai I, Benjamin H, Shmoish M, Chalifa-Caspi V, Shklar M, Ophir R, Shmueli. 2005 Genome-wide midrange transcription profiles reveal expression level relationships in human tissue specification. Bioinformatics 21, 650–659.

2. Graveley BR et al. 2011 The developmental transcriptome of Drosophila melanogaster. Nature 471, 473–479.

3. modENCODE Consortium et al. 2010 Identification of functional elements and regulatory circuits by Drosophila modENCODE. Science 330, 1787–1797.

4. Brunet Avalos C, Maier GL, Bruggmann R, Sprecher SG. 2019 Single cell transcriptome atlas of the Drosophila larval brain. Elife 8, e50354.

5. Corrales M et al. 2022 A single-cell transcriptomic atlas of complete insect nervous systems across multiple life stages. Neural Dev. 17, 8.

6. Duret L, Mouchiroud D. 2000 Determinants of substitution rates in mammalian genes: expression pattern affects selection intensity but not mutation rate. Molecular biology and evolution 17, 68–070.

7. Cardoso-Moreira M et al. 2019 Gene expression across mammalian organ development. Nature 571, 505–509.

8. Sheehan MJ, Miller SE. 2025 Linking individual fitness to the evolution of cognition. Philos. Trans. R. Soc. Lond. B Biol. Sci. 380, 20240122.

9. Freedman AH, Sackton TB. 2025 Rethinking eco-evo studies of gene expression for non-model organisms in the genomic era. Mol. Ecol. 34, e17378.

10. Oppenheim SJ, Baker RH, Simon S, DeSalle R. 2015 We can’t all be supermodels: the value of comparative transcriptomics to the study of non-model insects: Comparative transcriptomics of non-model insects. Insect Mol. Biol. 24, 139–154.

11. Orr SE, Goodisman MA. 2023 Social insect transcriptomics and the molecular basis of caste diversity. Curr Opin Insect Sci 57, 101040.

12. Feldmeyer B, Elsner D, Foitzik S. 2014 Gene expression patterns associated with caste and reproductive status in ants: worker-specific genes are more derived than queen-specific ones. Mol. Ecol. 23, 151–161.

13. Wyatt CDR, Bentley MA, Taylor D, Favreau E, Brock RE, Taylor BA, Bell E, Leadbeater E, Sumner S. 2023 Social complexity, life-history and lineage influence the molecular basis of castes in vespid wasps. Nat. Commun. 14, 1046.

14. Gräff J, Jemielity S, Parker JD, Parker KM, Keller L. 2007 Differential gene expression between adult queens and workers in the ant Lasius niger. Mol. Ecol. 16, 675–683.

15. Grozinger CM, Fan Y, Hoover SER, Winston ML. 2007 Genome-wide analysis reveals differences in brain gene expression patterns associated with caste and reproductive status in honey bees (Apis mellifera). Mol. Ecol. 16, 4837–4848.

16. Kapheim KM et al. 2020 Developmental plasticity shapes social traits and selection in a facultatively eusocial bee. Proc. Natl. Acad. Sci. U. S. A. 117, 13615–13625.

17. Qiu B et al. 2022 Canalized gene expression during development mediates caste differentiation in ants. *Nat*. Ecol. Evol. 6, 1753–1765.

18. Barkdull M, Moreau CS. 2026 Phenotypic plasticity in turtle ants has opposing evolutionary consequences for genes and regulatory loci. Evolution 80, 554–569.

19. Warner MR, Qiu L, Holmes MJ, Mikheyev AS, Linksvayer TA. 2019 Convergent eusocial evolution is based on a shared reproductive groundplan plus lineage-specific plastic genes. Nat. Commun. 10, 2651.

20. Robinson GE, Grozinger CM, Whitfield CW. 2005 Sociogenomics: social life in molecular terms. Nat. Rev. Genet. 6, 257–270.

21. Rittschof CC, Robinson GE. 2016 Behavioral Genetic Toolkits: Toward the Evolutionary Origins of Complex Phenotypes. Curr. Top. Dev. Biol.

22. Baldwin MW, Toda Y, Nakagita T, O’Connell MJ, Klasing KC, Misaka T, Edwards SV, Liberles SD. 2014 Sensory biology. Evolution of sweet taste perception in hummingbirds by transformation of the ancestral umami receptor. Science 345, 929–933.

23. McBride CS, Baier F, Omondi AB, Spitzer SA, Lutomiah J, Sang R, Ignell R, Vosshall LB. 2014 Evolution of mosquito preference for humans linked to an odorant receptor. Nature 515, 222–227.

24. Auer TO, Shahandeh MP, Benton R. 2021 Drosophila sechellia: A genetic model for behavioral evolution and neuroecology. Annu. Rev. Genet. 55, 527–554.

25. Legan AW, Jernigan CM, Miller SE, Fuchs MF, Sheehan MJ. 2021 Expansion and Accelerated Evolution of 9-Exon Odorant Receptors in Polistes Paper Wasps. Mol. Biol. Evol. 38, 3832–3846.

26. Leal WS. 2026 Odorant reception in insects: Functional and evolutionary perspectives. Annu. Rev. Entomol. 71, 275–297.

27. Pellen Y, Vizueta J, Beck E, Liebig J, Schrader L, Privman E. 2026 Adaptive evolution of odorant receptors is associated with elaborations of social organization in ants. Mol. Biol. Evol. 43, msag103.

28. Miller CH, Campbell P, Sheehan MJ. 2020 Distinct evolutionary trajectories of V1R clades across mouse species. BMC Evol. Biol. 20, 1–16.

29. Korsching SI. 2025 Evolution of vertebrate olfactory receptor repertoires and their function. Curr. Opin. Behav. Sci. 61, 101483.

30. Lassance J-M, Kautt A, Gozashti L, Hoekstra H. 2025 The functional and genetic architecture of olfaction in deer mice. bioRxiv., 2025.05.12.653383. (doi:10.1101/2025.05.12.653383)

31. Gautam S, McKenzie S, Katzke J, Hita Garcia F, Yamamoto S, Economo EP. 2024 Evolution of odorant receptor repertoires across Hymenoptera is not linked to the evolution of eusociality. Proc. Biol. Sci. 291, 20241280.

32. Mikhailova AA, Rinke S, Harrison MC. 2024 Genomic signatures of eusocial evolution in insects. Curr. Opin. Insect Sci. 61, 101136.

33. McKenzie SK, Fetter-Pruneda I, Ruta V, Kronauer DJC. 2016 Transcriptomics and neuroanatomy of the clonal raider ant implicate an expanded clade of odorant receptors in chemical communication. Proc. Natl. Acad. Sci. U. S. A. 113, 14091–14096.

34. Pask GM et al. 2017 Specialized odorant receptors in social insects that detect cuticular hydrocarbon cues and candidate pheromones. Nat. Commun. 8, 297.

35. Zhou X, Slone JD, Rokas A, Berger SL, Liebig J, Ray A, Reinberg D, Zwiebel LJ. 2012 Phylogenetic and transcriptomic analysis of chemosensory receptors in a pair of divergent ant species reveals sex-specific signatures of odor coding. PLoS Genet. 8, e1002930.

36. Karpe SD, Jain R, Brockmann A, Sowdhamini R. 2016 Identification of complete repertoire of Apis florea odorant receptors reveals complex orthologous relationships with Apis mellifera. Genome Biology and Evolution 8, 2879–2895.

37. Ryba AR, McKenzie SK, Olivos-Cisneros L, Clowney EJ, Pires PM, Kronauer DJC. 2020 Comparative development of the ant chemosensory system. Curr. Biol. 30, 3223–3230.e4.

38. West Eberhard MJ. 1969 The Social Biology of Polistine Wasps. Ann Arbor: Museum of Zoology, University of Michigan.

39. Miller SE et al. 2018 WASPnest: a worldwide assessment of social Polistine nesting behavior. Ecology 99, 2405.

40. Jernigan CM, Mammen LCC, Brown RD, Sheehan MJ. 2024 Paper wasps: A model clade for social cognition. 89, 102928.

41. Jandt JM, Suryanarayanan S, Hermanson JC, Jeanne RL, Toth AL. 2017 Maternal and nourishment factors interact to influence offspring developmental trajectories in social wasps. Proc. R. Soc. B 284, 20170651.

42. Gamboa GJ. 2004 Kin recognition in eusocial wasps. Ann. Zool. Fennici 41, 789–808.

43. Cameron SA. 1986 Brood care by males of Polistes major (Hymenoptera: Vespidae). J. Kans. Entomol. Soc. 59, 183–185.

44. Makino S. 1993 Sexual differences in larval feeding behavior in a paper wasp, Polistes jadwigae (Hymenoptera, Vespidae). J. Ethol. 11, 73–75.

45. Izzo AS, Tibbetts EA. 2012 Spotting the top male: sexually selected signals in male Polistes dominulus wasps. Anim. Behav. 83, 839–845.

46. Polak M. 1993 Competition for landmark territories among male Polistes canadensis (L) (Hymenoptera, Vespidae) -Large-size advantage and alternative mate-acquisition tactics. Behav. Ecol. 4, 325–331.

47. Post DC, Jeanne RL. 1983 Male Reproductive Behavior of the Social Wasp Polistes fascatus (Hymenoptera: Vespidae). Zeitschrift für Tierpsychologie 62, 157–171.

48. Yamane S. 1976 Morphological and taxonomic studies on vespine larvae, with reference to the phylogeny of the subfamily Vespinae (Hymenoptera: Vespidae). Insecta matsumurana. New series: journal of the Faculty of Agriculture Hokkaido University, series entomology 8, 1–45.

49. Miller SE, Legan AW, Henshaw MT, Ostevik KL, Samuk K, Uy FMK, Sheehan MJ. 2020 Evolutionary dynamics of recent selection on cognitive abilities. Proc. Natl. Acad. Sci. U. S. A. 117, 3045–3052.

50. Dobin A, Davis CA, Schlesinger F, Drenkow J, Zaleski C, Jha S, Batut P, Chaisson M, Gingeras TR. 2013 STAR: ultrafast universal RNA-seq aligner. Bioinformatics 29, 15–21.

51. Behrens C, Chatterjee M, Jernigan CM, Reed RD, Toth AL, Sheehan MJ. 2026 A single-cell transcriptomic atlas of paper wasp brains highlights Kenyon cells’ role in social behavior. bioRxiv. (doi:10.64898/2026.11.05.760234)

52. Anders S, Pyl PT, Huber W. 2015 HTSeq—a Python framework to work with high-throughput sequencing data. Bioinformatics 31, 166–169.

53. R Core Team. 2025 R: A language and environment for statistical computing. See https://www.R-project.org/.

54. Love MI, Huber W, Anders S. 2014 Moderated estimation of fold change and dispersion for RNA-seq data with DESeq2. Genome Biol. 15, 550.

55. Yang Z. 2007 PAML 4: phylogenetic analysis by maximum likelihood. Mol. Biol. Evol. 24, 1586–1591.

56. Capella-Gutiérrez S, Silla-Martínez JM, Gabaldón T. 2009 trimAl: a tool for automated alignment trimming in large-scale phylogenetic analyses. Bioinformatics 25, 1972–1973.

57. Zhou X, Rokas A, Berger SL, Liebig J, Ray A, Zwiebel LJ. 2015 Chemoreceptor evolution in hymenoptera and its implications for the evolution of eusociality. Genome Biol. Evol. 7, 2407–2416.

58. Yang J, Su AI, Li W-H. 2005 Gene expression evolves faster in narrowly than in broadly expressed mammalian genes. Mol. Biol. Evol. 22, 2113–2118.

59. Pandey AK, Lu L, Wang X, Homayouni R, Williams RW. 2014 Functionally enigmatic genes: a case study of the brain ignorome. PLoS One 9, e88889.

60. Rocha JJ, Jayaram SA, Stevens TJ, Muschalik N, Shah RD, Emran S, Robles C, Freeman M, Munro S. 2023 Functional unknomics: Systematic screening of conserved genes of unknown function. PLoS Biol. 21, e3002222.

61. Salzberg SL. 2019 Next-generation genome annotation: we still struggle to get it right. Genome Biol. 20, 92.

62. Schnoes AM, Brown SD, Dodevski I, Babbitt PC. 2009 Annotation error in public databases: misannotation of molecular function in enzyme superfamilies. PLoS Comput. Biol. 5, e1000605.

63. Yokoi K et al. 2025 Comprehensive expression data for two honey bee species, Apis mellifera and Apis cerana japonica. Sci. Data 12, 926.

64. Komarov N, Sprecher SG. 2022 The chemosensory system of the Drosophila larva: an overview of current understanding. Fly (Austin) 16, 1–12.

65. Sharkey CR, Partridge JC, Roberts NW. 2015 Polarization sensitivity as a visual contrast enhancer in the Emperor dragonfly larva, Anax imperator. J. Exp. Biol. 218, 3399–3405.

66. Fertin A, Casas J. 2007 Orientation towards prey in antlions: efficient use of wave propagation in sand. J. Exp. Biol. 210, 3337–3343.

67. Suryanarayanan S, Jeanne RL. 2008 Antennal drumming, trophallaxis, and colony development in the social WaspPolistes fuscatus(Hymenoptera: Vespidae). Ethology 114, 1201–1209.

68. Jeanne RL. 1980 Evolution of social behavior in the Vespidae. Annu. Rev. Entomol. 25, 371–396.

69. Jeanne RL, Gadau J, Fewell J. 2009 Vibrational signals in social wasps: a role in caste determination. Organization of insect societies: from genome to sociocomplexity. *Harvard University Press*, *Cambridge,* MA, 243–265.

70. Yan H et al. 2017 An engineered orco mutation produces aberrant social behavior and defective neural development in ants. Cell 170, 736–747.e9.

71. Trible W, Olivos-Cisneros L, McKenzie SK, Saragosti J, Chang N-C, Matthews BJ, Oxley PR, Kronauer DJC. 2017 Orco Mutagenesis causes loss of antennal lobe glomeruli and impaired social behavior in ants. Cell 170, 727–735.e10.

72. Meisel RP. 2011 Towards a more nuanced understanding of the relationship between sex-biased gene expression and rates of protein-coding sequence evolution. Mol. Biol. Evol. 28, 1893–1900.

73. Larsson MC, Domingos AI, Jones WD, Chiappe ME, Amrein H, Vosshall LB. 2004 Or83b encodes a broadly expressed odorant receptor essential for Drosophila olfaction. Neuron 43, 703–714.

74. Benton R, Sachse S, Michnick SW, Vosshall LB. 2006 Atypical membrane topology and heteromeric function of Drosophila odorant receptors in vivo. PLoS Biol. 4, e20.

75. Ågren L, Hallberg E. 1996 Flagellar sensilla of bumble bee males (Hymenopera, Apidae, Bombus). Apidologie (Celle) 27, 433–444.

76. Nakanishi A, Nishino H, Watanabe H, Yokohari F, Nishikawa M. 2009 Sex-specific antennal sensory system in the ant Camponotus japonicus: structure and distribution of sensilla on the flagellum. Cell Tissue Res. 338, 79–97.

77. Nishino H, Nishikawa M, Mizunami M, Yokohari F. 2009 Functional and topographic segregation of glomeruli revealed by local staining of antennal sensory neurons in the honeybee Apis mellifera. J. Comp. Neurol. 515, 161–180.

78. Mysore K, Shyamala BV, Rodrigues V. 2010 Morphological and developmental analysis of peripheral antennal chemosensory sensilla and central olfactory glomeruli in worker castes of Camponotus compressus (Fabricius, 1787). Arthropod Struct. Dev. 39, 310–321.

79. Ghaninia M, Berger SL, Reinberg D, Zwiebel LJ, Ray A, Liebig J. 2018 Antennal olfactory physiology and behavior of males of the ponerine ant Harpegnathos saltator. J. Chem. Ecol. 44, 999–1007.

80. Couto A, Lapeyre B, Thiéry D, Sandoz J-C. 2016 Olfactory pathway of the hornet Vespa velutina: New insights into the evolution of the hymenopteran antennal lobe. J. Comp. Neurol. 524, 2335–2359.

81. Couto A, Mitra A, Thiéry D, Marion-Poll F, Sandoz J-C. 2017 Hornets have it: A conserved olfactory subsystem for social recognition in Hymenoptera? Front. Neuroanat. 11, 48.

