## Supplemental files and code for "A developmental transcriptomic atlas of a paper wasp reveals when, where, and in which sex odorant receptors are expressed": Developmental_transcriptome_analysis.R

```
#Analyzing developmental transcriptome data of P. fuscatus
#Counts were generated via htseq against an updated annotation,
  #Updated PASA annotations had OR genes replaced with manual annotations from Legan 2021


#Load packages ----
library(DESeq2)
library(ggplot2)
library(scales)
library(pheatmap)
library(dplyr)
library(grid)
library(patchwork)


### Read in files #####
#Expression matrix of counts
htseq_counts <- as.data.frame(read.delim("htseq_count_matrix_processed.tsv", header=T))
row.names(htseq_counts)=htseq_counts$GeneID
htseq_counts$GeneID=NULL

#Sample metadata
meta <- read.csv("Metadata_processed.csv")
row.names(meta)=meta$Sample_ID

#NCBI gene information
    #ncbi names with added descriptions for genes 
ncbi_genes <- read.delim("ncbi_genes.tsv")
ncbi_genes <- ncbi_genes[,c("Name","Gene.ID")]
ncbi_genes$Symbol <- paste0("gene-LOC",ncbi_genes$Gene.ID)
ncbi_genes$Gene.ID <- NULL

#Polistes OR family information. Identifies 9-exon, L, O, and other families
  #This was previously published in Legan et al. 2021 Molecular Biology and Evolution
OR_metadata <- read.csv("Polistes_OR_metadata.csv", header=T)
#keep only Pfus information.
OR_metadata <- OR_metadata[grepl("Pfus",OR_metadata$OR_name, ignore.case=TRUE),]
OR_metadata <- OR_metadata[,c("OR_name","OR_subfamily")]
#Note: Fuscatus has 25 named families including orco and not including "Other/unclassified".
#Ungrouped OR genes as "Other"
OR_metadata$OR_subfamily[OR_metadata$OR_subfamily==""] <- "Other"
#For simplicity, only plotting groups if there are more than 3 members (except orco)
    #A, B, C, D, G, I, K, M, O, P, R, S, W, X, Z will be placed as "Other"
    #9-exon, E, F, H, J, L, Orco, Other, Q, T, V will be plotted
other_groups <- c("Unclassified", "A", "B", "C", "D", "G","I", "K", "M", "O", "P", "R", "S",
  "W", "X", "Z")
OR_metadata$OR_subfamily[
  OR_metadata$OR_subfamily %in% other_groups] <- "Other"
OR_metadata$OR_name <- paste0("gene-",OR_metadata$OR_name)
#Replace 121PSE with 121PN and 138PSE with 138PN. Minor discrepancy between metadata and naming within the gtf
OR_metadata$OR_name <- gsub("gene-PfusOR121PSE","gene-PfusOR121PN", OR_metadata$OR_name)
OR_metadata$OR_name <- gsub("gene-PfusOR138PSE","gene-PfusOR138PN", OR_metadata$OR_name)
row.names(OR_metadata) <- OR_metadata$OR_name
OR_metadata$OR_name <- NULL

#Differential expression between sexes across Hymenoptera species
DE <- read.csv("OR_L_9exon_differential_expression.csv")
#clean the dataset. Not all previously published values are easily plotted
DE$log2FC[is.infinite(DE$log2FC)] <- NA


#Genes belonging to other major receptor classes (gustatory, photo, IR) 
  #according to NCBI annotation
receptors <- read.csv("Wasp_receptors_ncbi.csv")
receptors$Symbol <- paste0("gene-", receptors$Symbol)
GR_genes <- subset(receptors, Class =="Gustatory" )
GR_genes <- GR_genes$Symbol
IR_genes <- subset(receptors, Class =="Ionotropic" )
IR_genes <- IR_genes$Symbol
PR_genes <- subset(receptors, Class =="Photoreceptor" )
PR_genes <- PR_genes$Symbol

#make an overall receptor dataframe including OR,IR,GR, and PR
receptor_metadata <- receptors[,c("Symbol","Class")]
row.names(receptor_metadata) <- receptor_metadata$Symbol
ORs <- OR_metadata
ORs$Symbol <- row.names(ORs)
ORs$Class <- "Odorant"
ORs$OR_subfamily <- NULL
receptor_metadata <- rbind(receptor_metadata, ORs)


#Reports the number of genes enriched in each stage/tissue grouping
  #Also reports the fraction and significance of uncharacterized genes enriched in each group
enrichment <- read.csv("stage_tissue_enrichment.csv")

#For each annotated gene, reports the classificiation (annotated, uncharacterized,...), 
  #overall dataset tau, and the maximum CPM and group with the max CPM
gene_classifications <- read.csv("gene_class_tau.csv")

#Evolutionary rate information (dS, dN, tau (non-head),..)
evo <- read.csv("or_specificity_evolution_arrays.csv")

#Total OR values and Orco expression for each stage/tissue, as well as putative maximum usable Orco
orco_coupling <- read.csv("group_OR_Orco.csv")
#

###   Plotting variables ####

#Plotting variables and order:
Stage_order<-c("L1","L3","L5","PreVoid","PostVoid","P1","P3","P5","Adult")
Tissue_order <-c("Antennae","Head","Thorax","Abdomen","Body","Whole")
Stage_color<-c("L1"="#3288BC","L3"="#67C3A6","L5"="#ABDDA4",
               "PreVoid"="#E6F598","PostVoid"="#FFFFBE","P1"="#FEE08B",
               "P3"="#FDAD61","P5"="#F46D43","Adult"="#D43E4F")
Tissue_shape<-c("Antennae"=8,"Head"=22,"Thorax"=24,"Abdomen"=25,
                "Body"=23,"Whole"=21)
Tissue_color <- c("Antennae"="#640015","Head"="#B10026","Thorax"="#FC4E2A",
                  "Abdomen"="#FD8D3C","Body"="#FEB24C","Whole"="#FDDD87")

#9-exon, E, F, H, J, L, Orco, Other, Q, T, V will be plotted
OR_family_color <- c("Orco"= "gray1", "9-exon"="#DC1F26","L"="#465786","E"="#358C64",
                     "V"="#9A416F","F"="#F9E416",  "J"="#823B1B","T"="#DE6CAE",
                     "H"="#B95150","Q"="#84E291", "Other"="#868887")
OR_family_order <- c("Orco", "9-exon","L","E","V","F","J","T","H","Q","Other")

#Revised colors for all OR families
OR_family_color2 <- c(
  "Orco" = "gray1",  "9-exon" = "#DC1F26",  "L" = "#465786",  "E" = "#358C64",
  "V" = "#9A416F",  "F" = "#F9E416",  "J" = "#823B1B",  "T" = "#DE6CAE",
  "H" = "#B95150",  "Q" = "#84E291",  "Other" = "#868887",  "Unclassified" = "#868887",
  "A" = "#868887",  "B" = "#868887",  "C" = "#868887",  "D" = "#868887",
  "G" = "#868887",  "I" = "#868887",  "K" = "#868887",  "M" = "#868887",
  "O" = "#868887",  "P" = "#868887",  "R" = "#868887",  "S" = "#868887",
  "W" = "#868887",  "X" = "#868887",  "Z" = "#868887")

#Revised family order to plot all families, including single and double member families
OR_family_order2 <- c(
  "Orco", "9-exon", "L", "E", "V", "F", "J", "T", "H", "Q", "Other",
  "Unclassified", "A", "B", "C", "D", "G", "I", "K", "M", "O", "P", "R", "S",
  "W", "X", "Z")

Receptor_class_color <- c("Odorant"="#DC1F26","Gustatory"= "green4",
                          "Ionotropic"="dodgerblue","Photoreceptor"="purple3")
#

#DESeq on full dataset ----
# Keep genes with at least 10 counts total across all samples
keep <- rowSums(htseq_counts) >= 10
htseq_counts <- htseq_counts[keep, ]
gene_names <- row.names(htseq_counts)

#Reorder 
meta <- meta[colnames(htseq_counts), ]
FullCountTable1 <- DESeqDataSetFromMatrix(
  countData = htseq_counts,
  colData = meta,
  design = ~ Stage_Tissue)
#Run DESeq
DIFseq1=DESeq(FullCountTable1, betaPrior = FALSE)
vsd=vst(DIFseq1)
#

###   Plotting PCA of dataset ----

#PCA of data
pca <- plotPCA(vsd, intgroup = c("Stage", "Tissue"), returnData = TRUE)
percentVar <- round(100 * attr(pca, "percentVar"))
#Order everything:
pca$Stage <- factor(
  pca$Stage,
  levels = Stage_order)
pca$Tissue <- factor(
  pca$Tissue,
  levels = Tissue_order)
#Figure 1B
pdf("PCA_all_samples.pdf", width = 6, height = 5)
ggplot(pca, aes(PC1, PC2,
                fill = Stage,
                shape = Tissue)) +
  geom_point(size = 4) +
  scale_shape_manual(values = Tissue_shape) +
  scale_fill_manual(values = Stage_color) +
  xlab(paste0("PC1: ", percentVar[1], "% variance")) +
  ylab(paste0("PC2: ", percentVar[2], "% variance")) +
  guides(fill = guide_legend(override.aes = list(
        shape = 21, colour = "black"))) +
  theme_classic() 
  dev.off()
#With sample names or stage_tissue names
ggplot(pca, aes(PC1, PC2, fill = Stage, shape = Tissue)) +
  geom_point(size = 2) +
  geom_text(aes(label = Sample_ID),
            vjust = -0.8, size = 2) +
  scale_shape_manual(values = Tissue_shape) +
  scale_fill_manual(values = Stage_color) +
  xlab(paste0("PC1: ", percentVar[1], "% variance")) +
  ylab(paste0("PC2: ", percentVar[2], "% variance")) +
  guides(fill = guide_legend(
      override.aes = list(
        shape = 21,
        colour = "black"))) +
  theme_classic()

### Plot Without adults to visualize developmental shifts
vsd_noadult <- vsd[, vsd$Stage != "Adult"]
pca <- plotPCA(vsd_noadult, intgroup = c("Stage", "Tissue"), returnData = TRUE)
percentVar <- round(100 * attr(pca, "percentVar"))

#Order everything:
pca$Stage <- factor(
  pca$Stage,
  levels = Stage_order)
pca$Tissue <- factor(
  pca$Tissue,
  levels = Tissue_order)
#Plot Figure 1C
pdf("PCA_noadult_samples.pdf", width = 6, height = 5)
ggplot(pca, aes(PC1, PC2,
                fill = Stage,
                shape = Tissue)) +
  geom_point(size = 4) +
  scale_shape_manual(values = Tissue_shape) +
  scale_fill_manual(values = Stage_color) +
  xlab(paste0("PC1: ", percentVar[1], "% variance")) +
  ylab(paste0("PC2: ", percentVar[2], "% variance")) +
  guides(fill = guide_legend(override.aes = list(
    shape = 21, colour = "black"))) +
  theme_classic() 
dev.off()


###   Plotting sample-level heatmaps ----
#Take the vsd from the overall DESeq object
sample_cor <- cor(assay(vsd))

# Annotation dataframe
ann <- data.frame(
  Stage = vsd$Stage,
  Tissue = vsd$Tissue)
rownames(ann) <- colnames(vsd)

ann_colors <- list(
  Stage = Stage_color,
  Tissue = Tissue_color)

ann$Stage <- factor(
  ann$Stage,
  levels = Stage_order)
ann$Tissue <- factor(
  ann$Tissue,
  levels = Tissue_order)

#Correlation rather than distance metrics
pdf("Cor_heatmap_all_samples.pdf", width = 8, height = 6.5)
pheatmap(
  sample_cor,
  annotation_col = ann,
  annotation_row = ann,
  annotation_colors = ann_colors,
  clustering_distance_rows = sampleDists,
  clustering_distance_cols = sampleDists,
  fontsize_row = 4,
  fontsize_col=4,
  show_rownames=FALSE,
  show_colnames=FALSE)
dev.off()


####  Plotting normalized heatmaps, ORs ----
norm_counts <- counts(DIFseq1, normalized = TRUE)
OR_genes <- rownames(htseq_counts)[grep("Pfus", rownames(htseq_counts))]
norm_counts_OR <- norm_counts[OR_genes, ]
annotation_sub <- meta[, c("Stage", "Tissue"), drop = FALSE]

#row annotation
annotation_gene <- OR_metadata
# Keep genes in count matrix
annotation_gene <- annotation_gene[
  rownames(annotation_gene) %in% rownames(norm_counts_OR),
  ,drop = FALSE]
norm_counts_OR <- norm_counts_OR[
  rownames(norm_counts_OR) %in% rownames(annotation_gene),
  ,drop = FALSE]

annotation_gene <- annotation_gene[rownames(norm_counts_OR), , drop = FALSE]
# order by OR family
annotation_gene$OR_subfamily <- factor(
  annotation_gene$OR_subfamily,
  levels = OR_family_order)

row_ord <- order(annotation_gene$OR_subfamily)

annotation_gene <- annotation_gene[row_ord, , drop = FALSE]
norm_counts_OR  <- norm_counts_OR[row_ord, , drop = FALSE]
annotation_gene$gene <- NULL
meta$Stage <- factor(meta$Stage, levels = Stage_order)
meta$Tissue <- factor(
  meta$Tissue,
  levels = c("Whole","Body",
             "Abdomen","Thorax",
             "Head","Antennae" ))

ord <- order(meta$Tissue, meta$Stage)
norm_counts_OR <- norm_counts_OR[, ord]
annotation_sub <- meta[, c("Stage", "Tissue"), drop = FALSE]
annotation_sub <- annotation_sub[ord, ]

ann_colors_wgenes <- list(
  Stage = Stage_color,
  Tissue = Tissue_color,
  OR_subfamily = OR_family_color)

pheatmap(
  norm_counts_OR,
  color = c(
    "#FFFFFF",
    "#D0E1F2",
    "#9ECAE1",
    "#3182BD",
    "#08519C"),
  breaks = c(-1, 0, 10, 50, 100, 120),
  legend_breaks = c(0, 10, 50, 100, 120),
  legend_labels = c("0", "0-10", "10-50", "50-100", "100+"),
  annotation_col = annotation_sub,
  annotation_row = annotation_gene,
  annotation_colors = ann_colors_wgenes,
  show_rownames = FALSE,
  show_colnames = FALSE,
  cluster_rows = FALSE,
  cluster_cols = FALSE)

    #Plot with tau values as well: 
norm_counts <- counts(DIFseq1, normalized = TRUE)
OR_genes <- rownames(htseq_counts)[grep("Pfus", rownames(htseq_counts))]
norm_counts_OR <- norm_counts[OR_genes, ]
annotation_sub <- meta[, c("Stage", "Tissue"), drop = FALSE]

#row annotation
annotation_gene <- OR_metadata
annotation_gene$gene <- row.names(annotation_gene)
#match naming system
evo$OR_name <- paste0("gene-",evo$OR_name)

annotation_gene <- merge(
  annotation_gene,
  evo[, c("OR_name", "tau_nonhead")],
  by.x = "gene", by.y="OR_name",
  all.x = TRUE
)
rownames(annotation_gene) <- annotation_gene$gene
annotation_gene$gene <- NULL
# Keep genes in count matrix
annotation_gene <- annotation_gene[
  rownames(annotation_gene) %in% rownames(norm_counts_OR),
  ,drop = FALSE]
norm_counts_OR <- norm_counts_OR[
  rownames(norm_counts_OR) %in% rownames(annotation_gene),
  ,drop = FALSE]

annotation_gene <- annotation_gene[rownames(norm_counts_OR), , drop = FALSE]
# order by OR family
annotation_gene$OR_subfamily <- factor(
  annotation_gene$OR_subfamily,
  levels = OR_family_order)

row_ord <- order(
  annotation_gene$OR_subfamily,
  annotation_gene$tau_nonhead,
  na.last = TRUE)

annotation_gene <- annotation_gene[row_ord, , drop = FALSE]
norm_counts_OR  <- norm_counts_OR[row_ord, , drop = FALSE]
annotation_gene$gene <- NULL
meta$Stage <- factor(meta$Stage, levels = Stage_order)
meta$Tissue <- factor(
  meta$Tissue,
  levels = c("Whole","Body",
             "Abdomen","Thorax",
             "Head","Antennae" ))

ord <- order(meta$Tissue, meta$Stage)
norm_counts_OR <- norm_counts_OR[, ord]
annotation_sub <- meta[, c("Stage", "Tissue"), drop = FALSE]
annotation_sub <- annotation_sub[ord, ]

ann_colors_wgenes <- list(
  Stage = Stage_color,
  Tissue = Tissue_color,
  OR_subfamily = OR_family_color,
  tau_nonhead = colorRampPalette(
    rev(c("lightblue", "yellow", "red"))
  )(100))

annotation_gene <- annotation_gene[,c("tau_nonhead", "OR_subfamily")]


pdf("OR_heatmap.pdf", 
    width = 6.4, height = 5.4)
pheatmap(
  norm_counts_OR,
  color = c(
    "#FFFFFF",
    "#D0E1F2",
    "#9ECAE1",
    "#3182BD",
    "#08519C"),
  breaks = c(-1, 0, 10, 50, 100, 120),
  legend_breaks = c(0, 10, 50, 100, 120),
  legend_labels = c("0", "0-10", "10-50", "50-100", "100+"),
  annotation_col = annotation_sub,
  annotation_row = annotation_gene,
  annotation_colors = ann_colors_wgenes,
  show_rownames = FALSE,
  show_colnames = FALSE,
  cluster_rows = FALSE,
  cluster_cols = FALSE)
dev.off()


#Breadth of tissue expression using non-head tau values ----

#scatterplot, currently used
evo$Tissues <- evo$groups_detected_outside_antennae +1
ggplot(evo,
       aes(x=Tissues,
           y=tau_nonhead,
           colour = Tissues > 10)) +
  geom_point() + theme_classic() +
  xlab("Number of tissues expressed") + ylab("Tau (expression specificity)") +
  theme(legend.position="none") +
  scale_colour_manual(values=c("grey70","dodgerblue4"))


#


#Orco coupling with OR expression ----

#Is OR expression constrained by orco in earlier stages?

orco_coupling$group <- orco_coupling$Stage_Tissue

group_order <- c("L1Whole", "L3Body",
                 "L5Body","PreVoidBody","PostVoidBody",
                 "P3Abdomen","P5Abdomen","AdultAbdomen",
                 "P1Thorax","P3Thorax",
                 "P5Thorax","AdultThorax",
                 "L3Head","L5Head",
                 "PreVoidHead","PostVoidHead","P1Head","P3Head",
                 "P5Head","AdultHead","AdultAntennae")

#Background splitting
widths <- c(1, 4, 3, 4, 8, 1)
starts <- cumsum(c(0, head(widths, -1))) + 0.5
ends <- starts + widths

bg <- data.frame(
  xmin = starts,  xmax = ends,
  ymin = 1,  ymax = 6000,
  fill = c(
    "#FDDD87","#FEB24C",
    "#FD8D3C","#FC4E2A",
    "#B10026","#640015" ))

#Plot Figure 2C
ggplot(orco_coupling, aes(x = factor(group, levels = group_order))) +
  geom_rect(data = bg,aes(
    xmin = xmin,  xmax = xmax,
    ymin = ymin,  ymax = ymax),
    fill = bg$fill, alpha = 0.5,
    inherit.aes = FALSE)+  
  geom_segment(aes(xend = group,y = OR_capacity_from_Orco,yend = sum_OR_CPM),
               colour = "#cfcfcf",  linewidth = 0.8) +
  geom_point(aes(y = sum_OR_CPM),
             size = 2.5, colour = "#222222") +
  geom_point(aes(y = OR_capacity_from_Orco),
             size = 2.5,  shape = 21,
             fill = "white",  colour = "#222222") +
  geom_text(data = subset(orco_coupling, group != "AdultAntennae"),
            aes(y = sum_OR_CPM * 1.5,
                label = round(100 * min_share_OR_beyond_Orco)),
            size = 3.5) +
  scale_y_log10() +
  coord_cartesian(ylim = c(1, 6000)) +
  labs(x = NULL,  y = "CPM (log scale)" ) +
  theme_classic() +
  theme(axis.text.x = element_text(
    angle = 60,  hjust = 1,  size = 12),
    legend.position = "none") +
  theme(panel.grid.major.x = element_blank(),
        panel.grid.minor = element_blank())

#


#Plot normalized counts of sensory pathway genes ----
library(tidyverse)


norm_counts <- counts(DIFseq1, normalized = TRUE)
gene_info <- tibble(
  gene = c(
    #GR
    "gene-LOC122522943",    "gene-LOC122522940",    "gene-LOC122514621",
    "gene-LOC122514624",    "gene-LOC122514645",    "gene-LOC122514646",
    "gene-LOC122523014",    "gene-LOC122523215",
    #IR
    "gene-LOC122526377",    "gene-LOC122515929",    "gene-LOC122516807",
    "gene-LOC122516731",    "gene-LOC122519900",    "gene-LOC122520187",
    "gene-LOC122520853",    "gene-LOC122520894",    "gene-LOC122524104",
    "gene-LOC122524179",    "gene-LOC122523900",
    
    #opsins
    "gene-LOC122520532","gene-LOC122525999","gene-LOC122515254",#opsins
    #Orco
    "gene-PfusOrco"),
  
  receptor_group = c(
    rep("Gustatory Receptors", 8),
    rep("Ionotropic Receptors", 11),
    rep("Opsins",3),
    "Orco"))


# Grab genes_list from norm_counts, retain Head samples, calculate the mean
# for replicate samples at each stage, and plot one line per gene
genes_list <- gene_info$gene

# Build expression table
head_expression <- norm_counts[
  intersect(genes_list, rownames(norm_counts)),
  meta$Sample_ID[meta$Tissue == "Head" | meta$Stage == "L1"],
  drop = FALSE] %>%
  as.data.frame() %>%
  rownames_to_column("gene") %>%
  pivot_longer(
    cols = -gene,
    names_to = "Sample_ID",
    values_to = "expression"  ) %>%
  left_join(
    meta %>% select(Sample_ID, Stage),
    by = "Sample_ID"  ) %>%
  mutate(
    Stage = factor(Stage, levels = Stage_order),
    Stage_number = as.numeric(Stage),
    expression = log2(expression + 1)  ) %>%
  left_join(gene_info, by = "gene")

# Means for each gene at each stage
head_expression_mean <- head_expression %>%
  group_by(
    gene,    receptor_group,
    Stage,    Stage_number) %>%
  summarise(
    expression = mean(expression, na.rm = TRUE),
    .groups = "drop"  )

# Calculate change relative to L1
head_expression_mean <- head_expression_mean %>%
  group_by(gene) %>%
  mutate(
    FC_L1 = expression - expression[Stage == "L1"]) %>%
  ungroup()

# Group averages
group_means <- head_expression_mean %>%
  group_by(receptor_group, Stage, Stage_number) %>%
  summarise(
    mean_fc = mean(FC_L1, na.rm = TRUE),
    .groups = "drop")

# Background shading
p1 <- match("P1", Stage_order)
adult_start <- min(grep("Adult", Stage_order, ignore.case = TRUE))

background <- data.frame(
  period = c("Larva", "Pupa", "Adult"),
  xmin = c(0.5, p1 - 0.5, adult_start - 0.5),
  xmax = c( p1 - 0.5,   adult_start - 0.5,
            length(Stage_order) + 0.5  ))


head_expression_mean$receptor_group <- factor(head_expression_mean$receptor_group,
                                              levels=c("Orco","Gustatory Receptors",
                                                       "Ionotropic Receptors","Opsins"))


# Plot Figure 2D
pdf("sensory_lineplot_FC_relative_L1.pdf", 
    width = 8.7, height = 3.6)
ggplot() +
  geom_rect(data = background,
    aes(xmin = xmin,  xmax = xmax,
        ymin = -Inf,  ymax = Inf,      fill = period),
        alpha = 0.2,  show.legend = FALSE) +
  geom_hline(  yintercept = 0,linetype = "dashed",color = "black") +
  
  # Individual genes
  geom_line(data = head_expression_mean,
            aes(x = Stage_number,   y = FC_L1,
                group = gene,  color = receptor_group),
            alpha = 0.25,  linewidth = 0.8) +
  
  geom_point(data = head_expression_mean,
             aes(x = Stage_number,  y = FC_L1, color = receptor_group),
             alpha = 0.25, size = 1) +
  
  # Group means
  geom_line(data = group_means,
            aes(x = Stage_number, y = mean_fc,
                color = receptor_group),
            linewidth = 2) +
  
  geom_point(data = group_means,
             aes(x = Stage_number,  y = mean_fc, color = receptor_group),
             size = 3) +
  
  scale_x_continuous(
    breaks = seq_along(Stage_order),
    labels = Stage_order) +
  
  scale_fill_manual(
    values = c(Larva = "gray90",  Pupa = "gray70", Adult = "gray40")) +
  labs( x = "",  y = expression(
    log[2]~"(Fold Change) relative to Stage L1"  ),
    color = "Receptor Class"  ) +
  theme_classic() +
  theme(axis.text.x = element_text(
      angle = 45,    hjust = 1)) + 
  scale_colour_manual(values=c("#4D4D4D","#C44E52","#4C72B0","#8172B2")) +
  theme(legend.position = c(0.1, 0.95),legend.justification = c(0, 1))
dev.off()

#


#Expression metrics of uncharacterized genes ----
#how many uncharacterized genes are present in the P. fuscatus genome, 
#and how many are detected across the developmental transcriptome? 

library(stringr)

#table of classifications
table(gene_classifications$cat)


#How many genes are uncharacterized?
sum(gene_classifications$cat == "uncharacterized") / length(gene_classifications$cat)
#14.94%

#How many uncharacterized genes reach at least 1cpm in a sample?
sum(gene_classifications$cat == "uncharacterized" & gene_classifications$maxcpm >= 1.0, na.rm = TRUE)

#proportion of uncharacterized genes that get above 1.0 cpm? 
sum(gene_classifications$cat == "uncharacterized" & gene_classifications$maxcpm >= 1.0, na.rm = TRUE)/
  sum(gene_classifications$cat == "uncharacterized")
#appx 80.15564 %

#how many genees total get at least 1cpm?
sum(gene_classifications$maxcpm >= 1.0)
#annotated genes? Include both "annotated" and the manually annotated
(sum(gene_classifications$cat %in% c("annotated", "curated_chemoreceptor") &
       gene_classifications$maxcpm >= 1.0, na.rm = TRUE)) /
  (sum(gene_classifications$cat %in% c("annotated", "curated_chemoreceptor"),
       na.rm = TRUE))
#appx 96.68609 %, so 3.31391 are not detected

#is there a difference between the groups?
tab <- matrix(
  c(sum(gene_classifications$cat == "uncharacterized" & gene_classifications$maxcpm < 1),
    sum(gene_classifications$cat == "uncharacterized" & gene_classifications$maxcpm >= 1),
    sum(gene_classifications$cat %in% c("annotated", "curated_chemoreceptor") & gene_classifications$maxcpm < 1),
    sum(gene_classifications$cat %in% c("annotated", "curated_chemoreceptor") & gene_classifications$maxcpm >= 1)),
  nrow = 2,  byrow = TRUE)

rownames(tab) <- c("uncharacterized", "annotated")
colnames(tab) <- c("<1CPM", ">=1CPM")

chisq.test(tab)

#Examine tau, calculated across all stage x tissue x sex groups.
#median tau for uncharacterized genes
# Median tau for uncharacterized genes
median(gene_classifications$tau[gene_classifications$cat == "uncharacterized" &
    gene_classifications$maxcpm >= 1.0], na.rm = TRUE)

# Median tau for annotated genes (including curated chemoreceptors)
median(gene_classifications$tau[gene_classifications$cat %in% c("annotated", "curated_chemoreceptor") &
    gene_classifications$maxcpm >= 1.0], na.rm = TRUE)

# Wilcoxon rank-sum test
wilcox.test(gene_classifications$tau[gene_classifications$cat == "uncharacterized" &
      gene_classifications$maxcpm >= 1.0],
  gene_classifications$tau[gene_classifications$cat %in% c("annotated", "curated_chemoreceptor") &
      gene_classifications$maxcpm >= 1.0],
  alternative = "two.sided",exact = FALSE)

#a tau > 0.75 represents high specificity. Are annotated vs uncharacterized expected to differ in high specificity?
#filter to expressed genes
filtered_genes <- subset(
  gene_classifications,
  maxcpm >= 1.0 & !is.na(tau) &
    cat %in% c("uncharacterized", "annotated", "curated_chemoreceptor"))

#combine annotated categories to deal with the separate annotated and manual chemosensory groups
filtered_genes$group <- ifelse(
  filtered_genes$cat == "uncharacterized",
  "uncharacterized",
  "annotated")

#high specificity classification
filtered_genes$high_tau <- filtered_genes$tau > 0.75
specificity_table <- table(filtered_genes$group, filtered_genes$high_tau)

# View percentages within each group
prop.table(specificity_table, margin = 1) * 100

#Test significance
chisq.test(specificity_table, correct = FALSE)
#

#Enrichment of uncharacterized genes ----
#Is expression of uncharacterized genes enriched at certain times or in specific tissues? 


#mutate the df to deal with sex information
enrichment2 <- enrichment %>%
  mutate(
    sex = case_when(
      str_detect(group, "_Female$") ~ "Female",
      str_detect(group, "_Male$") ~ "Male",
      TRUE ~ "Developing"),
    group_simple = group %>%
      str_remove("_Female$") %>%
      str_remove("_Male$"))

group_order2 <- c("L1Whole","L3Head", "L3Body",
                  "L5Head","L5Body","PreVoidHead", "PreVoidBody",
                  "PostVoidHead","PostVoidBody",
                  "P1Head","P1Thorax","P3Head","P3Thorax","P3Abdomen",
                  "P5Head","P5Thorax","P5Abdomen",
                  "AdultAntennae","AdultHead","AdultThorax", "AdultAbdomen")
enrichment2$group_simple <- factor(enrichment2$group_simple, levels=group_order2)
enrichment2$stage <- factor(enrichment2$stage, levels=c(Stage_order))

#background plotting of stage grouping 
widths <- c(1,2,2,2,2,
            2,3,3,
            4)
starts <- cumsum(c(0, head(widths, -1))) + 0.5
ends <- starts + widths

bg <- data.frame(
  xmin = starts,  xmax = ends,
  ymin = 0,  ymax = 3.2,
  fill = c(
    "#3288BC","#67C3A6","#ABDDA4",
    "#E6F598","#FFFFBE","#FEE08B",
    "#FDAD61","#F46D43","#D43E4F"))

#average per stage

stage_summary <- enrichment2 %>%
  filter(cat == "uncharacterized") %>%
  group_by(stage) %>%
  summarize(OR = mean(OR),
            .groups = "drop") %>%
  mutate(x = c(1, 2.5, 4.5, 6.5, 8.5,
               10.5,13,16, 19.5))

#Plots OR across stages and tissues. Figure 1D
pdf("uncharacterized_enrichment.pdf", width = 10, height = 3.2)
ggplot(subset(enrichment2, cat == "uncharacterized"),
       aes(x = group_simple,  y = OR,
           shape = sex,
           fill = p_BH < 0.05)) +
  geom_rect(
    data = bg,
    aes(xmin = xmin,  xmax = xmax,
        ymin = 0,   ymax = 3.2),
    fill = bg$fill,
    alpha = 0.4, inherit.aes = FALSE)+
  geom_point(size = 3,
             position = position_dodge(width = 0.75)) +
  geom_linerange(aes(ymin = lo,  ymax = hi),
                 position = position_dodge(width = 0.75)) +
  theme_classic() +
  theme(legend.position = "right",
        axis.text.x = element_text(
          angle = 60,  hjust = 1,
          size = 10)) +
  scale_fill_manual(
    name = "Significance", values = c(
      "FALSE" = "white","TRUE"  = "black" ),
    labels = c("FALSE" = "p > 0.05",
               "TRUE"  = "p < 0.05" )) +
  scale_shape_manual(values=c(21,24,22)) +
  ylab("Odds ratio\n(uncharacterized vs annotated genes)") + xlab("")+
  geom_hline(linetype = "dashed", 
             colour="dodgerblue4", yintercept = 1) +
  geom_line(data = stage_summary,
            aes(x = x, y = OR, group = 1),
            inherit.aes = FALSE,
            linewidth = 1.0,
            alpha=.5,
            colour = "black") +
  guides( fill = guide_legend(
    override.aes = list(
      shape = 21, colour = "black",
      fill = c("white", "black"),
      size = 4) ),
    shape=guide_legend(title="Sex"))
dev.off()

#


#Examine evolutionary rate across broadly/narrowly expressed genes ----- 
library(patchwork)

#Plot tau by subfamily
evo$subfamily <- factor(evo$subfamily, levels=OR_family_order2)
pdf("tau_x_subfamily.pdf", 
    width = 7, height = 2.5)
ggplot(evo, aes(y = tau_nonhead, x = subfamily, fill=subfamily)) +
  # Plot high tau points
  geom_boxplot(outlier.shape = NA) + 
  theme_classic() +
  xlab("OR subfamily") +
  ylab("Expression specificity\n(tau)") +
  geom_point(
    position = position_jitter(width = 0.2)) +
  theme(axis.text.x = element_text(angle = 45, size=8, hjust = 1)) +
  scale_fill_manual(values=OR_family_color2) + 
  theme(legend.position = "none") +
  geom_hline(yintercept = 0.75, linetype = "dashed", colour = "grey50") 
dev.off()


#Plot synonymous rate x tau
ds <- ggplot(evo, aes(x = tau_nonhead, y = dS_dom)) +
  #plot high tau points
  geom_point(
    data = subset(evo, tau_nonhead >= 0.75),
    aes(colour = nine_exon),alpha=.9,    size = 2) +
  #Plot broad points
  geom_point(
    data = subset(evo, tau_nonhead < 0.75),
    aes(fill = nine_exon),
    shape = 21,   colour = "black",    size = 3.0,  stroke = 1.0) +
  scale_colour_manual(values = c("grey70", "firebrick4")) +
  scale_fill_manual(values = c("grey70", "firebrick4")) +
  theme_classic() +
  labs(x = "Tau (expression specificity)",
       y = "dS (Synonymous),\nP. fuscatus vs. P. dominula") +
  theme(legend.position = "none") +
  scale_y_log10()

#Plot nonsynonymous rate x tau
dn <- ggplot(evo, aes(x = tau_nonhead, y = dN_dom)) +
  #plot high tau points
  geom_point(
    data = subset(evo, tau_nonhead >= 0.75),
    aes(colour = nine_exon),alpha=.9,    size = 2) +
  #Plot broad points
  geom_point(
    data = subset(evo, tau_nonhead < 0.75),
    aes(fill = nine_exon),
    shape = 21,   colour = "black",    size = 3.0,  stroke = 1.0) +
  scale_colour_manual(values = c("grey70", "firebrick4")) +
  scale_fill_manual(values = c("grey70", "firebrick4")) +
  theme_classic() +
  labs(x = "Tau (expression specificity)",
       y = "dN (Nonsynonymous),\nP. fuscatus vs. P. dominula") +
  theme(legend.position = "none") +
  scale_y_log10()

#Plot dN/dS rate vs tau
w <- ggplot(evo, aes(x = tau_nonhead, y = w_dom)) +
  #plot high tau points
  geom_point(
    data = subset(evo, tau_nonhead >= 0.75),
    aes(colour = nine_exon),alpha=.9,    size = 2) +
  #Plot broad points
  geom_point(
    data = subset(evo, tau_nonhead < 0.75),
    aes(fill = nine_exon),
    shape = 21,   colour = "black",    size = 3.0,  stroke = 1.0) +
  scale_colour_manual(values = c("grey70", "firebrick4")) +
  scale_fill_manual(values = c("grey70", "firebrick4")) +
  theme_classic() +
  labs(x = "Tau (expression specificity)",
       y = "dN/dS\nP. fuscatus vs. P. dominula") +
  theme(legend.position = "none") +
  scale_y_log10()

#Combine evolutionary rate plots, save
pdf("tau_x_dsdnomega.pdf", 
    width = 10, height = 4)
wrap_plots(ds, dn, w, ncol = 3)
dev.off()


#Calculate median rates across groups, and compare
evo <- evo %>%
  mutate(group = case_when(
    tau_nonhead < 0.75 ~ "broad",
    tau_nonhead > 0.75 ~ "narrow",
    TRUE ~ NA_character_
  ))

#median according to group (broad, narrow)
evo %>%
  group_by(group) %>%
  summarise(
    median_dS = median(dS_dom, na.rm = TRUE),
    median_dN = median(dN_dom, na.rm = TRUE),
    median_omega = median(w_dom, na.rm = TRUE),
    n = sum(!is.na(dS_dom)),
    .groups = "drop")

wilcox.test(dS_dom ~ group, data = evo)
wilcox.test(dN_dom ~ group, data = evo)
wilcox.test(w_dom ~ group, data = evo)

library(lmtest)
evo$array_size <- as.numeric(evo$array_size)
dsmodel <- lm(
  log(dS_dom) ~ tau_nonhead + antennae_CPM +  nine_exon + log2(array_size),
  data = evo)
summary(dsmodel)

dNmodel <- lm(
  log(dS_dom) ~ tau_nonhead + antennae_CPM +  nine_exon + log2(array_size),
  data = evo)
summary(dNmodel)

omegamodel <- lm(
  log(omega) ~ tau_nonhead + antennae_CPM +  nine_exon + log2(array_size),
  data = evo)
summary(omegamodel)

#Model according to class, not tau
evo$array_size <- as.numeric(evo$array_size)
dsmodel <- lm(
  log(dS_dom) ~ group + antennae_CPM +  nine_exon + log2(array_size),
  data = evo)
summary(dsmodel)

dNmodel <- lm(
  log(dS_dom) ~ group + antennae_CPM +  nine_exon + log2(array_size),
  data = evo)
summary(dNmodel)

omegamodel <- lm(
  log(omega) ~ group + antennae_CPM +  nine_exon + log2(array_size),
  data = evo)
summary(omegamodel)

#Plot array information
evo$array_size <- factor(evo$array_size)

#Save plot, breadth and array
pdf("tau_x_arraysize.pdf", 
    width = 7, height = 3)
ggplot(evo, aes(y = tau_nonhead, x = array_size)) +
  # Plot high tau points
  geom_boxplot(outlier.shape = NA) +
  geom_point(data = subset(evo, tau_nonhead >= 0.75),
             aes(colour = nine_exon), alpha = .9, size = 2,
             position = position_jitter(width = 0.2)) +
  # Plot broad points
  geom_point(data = subset(evo, tau_nonhead < 0.75),
             aes(fill = nine_exon),
             shape = 21, colour = "black",
             size = 3.0, stroke = 1.0,
             position = position_jitter(width = 0.2)) +
  theme_classic() +
  scale_colour_manual(name = NULL,
                      values = c("grey70", "firebrick4"),
                      labels = c("Other", "9-exon") ) +
  scale_fill_manual(    name = NULL,
                        values = c("grey70", "firebrick4"),
                        labels = c("Other", "9-exon") ) +
  xlab("Array size") +  ylab("Expression specificity (tau)") +
  theme(legend.position = c(0.85, 0.05),
        legend.justification = c(0, 0),
        legend.title = element_blank())
dev.off()


### Sex differences across adults ####
OR_metadata$gene <- rownames(OR_metadata)

#Calculate DE between sexes across each adult tissue
for(t in c("Antennae", "Head", "Thorax", "Abdomen")) {
  idx <- meta$Tissue == t & meta$Stage == "Adult"
  counts_t <- htseq_counts[, idx]
  meta_t <- meta[idx, ]
  meta_t$Sex <- factor(meta_t$Sex,
                       levels = c("Female", "Male"))
  dds <- DESeqDataSetFromMatrix(
    countData = counts_t,
    colData = meta_t,
    design = ~ Sex)
  keep <- rowSums(counts(dds) >= 10) >= 3
  dds <- dds[keep, ]
  dds <- DESeq(dds)
  res <- results(dds,
                 contrast = c("Sex", "Female", "Male"))
  res <- as.data.frame(res)
  res$gene <- row.names(res)
  #merge with ncbi names
  res <- merge(res, ncbi_genes, by.x="gene",by.y="Symbol",all.x=TRUE)
  res$log10pval <- -log10(res$pvalue)
  res <- merge(res, OR_metadata, by.x="gene",by.y="gene", all.x=TRUE)
  write.csv(res,
            paste0(t, "_Female_vs_Male_Adults.csv"),row.names=FALSE)
}

#Read the DE values in again if needed:
head_sex <- read.csv("Head_Female_vs_Male_Adults.csv")
abdomen_sex <- read.csv("Abdomen_Female_vs_Male_Adults.csv")
thorax_sex <- read.csv("Thorax_Female_vs_Male_Adults.csv")
ant_sex <- read.csv("Antennae_Female_vs_Male_Adults.csv")


head_sex$sig_0.05 <- ifelse(head_sex$padj <= 0.05, "S", "NS")
ant_sex$sig_0.05 <- ifelse(ant_sex$padj <= 0.05, "S", "NS")
abdomen_sex$sig_0.05 <- ifelse(abdomen_sex$padj <= 0.05, "S", "NS")
thorax_sex$sig_0.05 <- ifelse(thorax_sex$padj <= 0.05, "S", "NS")

#Overall sex-specific patterns
# Count sig genes by direction, each tissue
counts_df <- bind_rows(
  head_sex %>%
    filter(padj <= 0.05) %>%
    mutate(Tissue = "Head",
           Direction = ifelse(log2FoldChange > 0, "Male-biased", "Female-biased")) %>%
    count(Tissue, Direction),
  
  ant_sex %>%
    filter(padj <= 0.05) %>%
    mutate(Tissue = "Antennae",
           Direction = ifelse(log2FoldChange > 0, "Male-biased", "Female-biased")) %>%
    count(Tissue, Direction),
  
  thorax_sex %>%
    filter(padj <= 0.05) %>%
    mutate(Tissue = "Thorax",
           Direction = ifelse(log2FoldChange > 0, "Male-biased", "Female-biased")) %>%
    count(Tissue, Direction),
  
  abdomen_sex %>%
    filter(padj <= 0.05) %>%
    mutate(Tissue = "Abdomen",
           Direction = ifelse(log2FoldChange > 0, "Male-biased", "Female-biased")) %>%
    count(Tissue, Direction)) %>%
  mutate(n = ifelse(Direction == "Female-biased", -n, n))#Makes the downward bars work

table(ant_sex$sig_0.05, ant_sex$OR_subfamily)
table(abdomen_sex$sig_0.05, abdomen_sex$OR_subfamily)
table(head_sex$sig_0.05, head_sex$OR_subfamily)
table(thorax_sex$sig_0.05, thorax_sex$OR_subfamily)


#Plot overall DE patterns and OR specific patterns, sex bias
make_summary <- function(df, tissue) {
  
  or_genes <- !is.na(df$OR_subfamily) &
    df$OR_subfamily != "NA"
  sig_or <- sum(df$padj <= 0.05 & or_genes,
                na.rm = TRUE)
  detected_or <- sum(or_genes)
  tibble(
    Tissue = tissue,
    Group = c(
      "All genes",
      "Detected OR genes",
      "All OR genes"
    ),
    Percent = c(
      100 * sum(df$padj <= 0.05, na.rm = TRUE) /
        nrow(df),
      
      100 * sig_or / detected_or,
      
      100 * sig_or / 231
    ),
    Label = c(
      "",
      paste0(sig_or, "/", detected_or),
      paste0(sig_or, "/231")
    )
  )
}

plot_df <- bind_rows(
  make_summary(ant_sex, "Antennae"),
  make_summary(head_sex, "Head"),
  make_summary(thorax_sex, "Thorax"),
  make_summary(abdomen_sex, "Abdomen")
)

plot_df$Tissue <- factor(plot_df$Tissue,
                         levels = c("Antennae", "Head","Thorax","Abdomen"))
#Plot Figure 4B
pdf("Sex_bias_barplot.pdf", 
    width = 6.75, height = 4.11)
ggplot(plot_df,
       aes(Tissue, Percent, fill = Group)) +
  geom_col(position = position_dodge(width = 0.9)) +
  geom_text(
    aes(label = Label),
    position = position_dodge(width = 0.9),
    vjust = -0.3,   size = 3) +
  scale_fill_manual(values = c(
    "All genes" = "grey50",
    "Detected OR genes" = "#9ecae1",  
    "All OR genes" = "#2171b5"      ),name="") +
  theme_classic() +
  theme(panel.grid.major.y = element_line(
    color = "grey90",
    linewidth = 0.3), panel.grid.minor.y = element_blank())+
  scale_y_continuous(breaks = seq(0, 40, by = 10))+
  ylab("Sex-biased genes (%, FDR < 0.05)") +
  theme(legend.position = c(0.01, 0.95),
        legend.justification = c(0, 1))
dev.off()

#Is OR differential expression significantly less than background?
fisher_OR <- function(df, tissue) {
  
  or_genes <- !is.na(df$OR_subfamily) &
    df$OR_subfamily != "NA"
  
  sig <- !is.na(df$padj) & df$padj <= 0.05
  
  # Counts
  a <- sum(sig & or_genes)
  b <- sum(!sig & or_genes)
  
  c <- sum(sig & !or_genes)
  d <- sum(!sig & !or_genes)
  
  # Fisher's exact test
  test <- fisher.test(
    matrix(c(a, b, c, d), nrow = 2, byrow = TRUE),
    alternative = "two.sided"
  )
  
  tibble(
    Tissue = tissue,
    OR_DE = a,
    OR_total = a + b,
    nonOR_DE = c,
    nonOR_total = c + d,
    
    prop_OR = a / (a + b),
    prop_nonOR = c / (c + d),
    
    odds_ratio = unname(test$estimate),
    CI_lower = test$conf.int[1],
    CI_upper = test$conf.int[2],
    p_value = test$p.value
  )
}

# Run tests
fisher_results <- bind_rows(
  fisher_OR(ant_sex, "Antennae"),
  fisher_OR(head_sex, "Head"),
  fisher_OR(thorax_sex, "Thorax"),
  fisher_OR(abdomen_sex, "Abdomen")
) %>%
  mutate(
    p_adjusted = p.adjust(p_value, method = "BH")
  )

as.data.frame(fisher_results)

#

#Examine antennal patterns

#threshold and plotting
p_thresh <- min(ant_sex$log10pval[ant_sex$padj < 0.05], na.rm = TRUE)
ant_sex$OR_subfamily <- factor(ant_sex$OR_subfamily, 
                               levels=c(OR_family_order))

#Main figure panel 4a
pdf("Antennae_OR_volcano.pdf", 
    width = 4, height = 4.11)
ggplot(subset(ant_sex, OR_subfamily != "NA"),
       aes(x = log2FoldChange, y = log10pval, colour = OR_subfamily)) +
  geom_point() +  theme_bw() + ylab("-log10(pval)")+
  scale_colour_manual(values=OR_family_color, name="OR subfamily")+
  geom_hline(yintercept = p_thresh)
dev.off()


#Supplemental figure 2
pdf("OR_subfamily_antennae_logfc.pdf", 
    width = 7.5, height = 3.11)
ggplot( subset(ant_sex, OR_subfamily != "NA"),
        aes(x = OR_subfamily, y = log2FoldChange, fill = OR_subfamily)) +
  geom_hline(yintercept=0, alpha=.8, linetype="dashed", linewidth=.6)+
  geom_boxplot(outlier.shape = NA) +
  geom_point(
    position = position_jitter(width = 0.1),
    alpha = 0.6,size=1)+
  scale_fill_manual(values = OR_family_color, name="OR subfamily") +
  theme_classic() +
  ylab("log2 Fold Change") +
  xlab("") + theme(legend.position="none")
dev.off()
#

#Plot fold change across species:
DE$Species <- factor(DE$Species, levels=c("Polistes fuscatus",
                                          "Apis florea", "Camponotus floridanus",
                                          "Harpegnathos saltator", "Ooceraea biroi"))
#9exon
p1 <- ggplot(subset(DE, Subfamily =="9-exon"),
             aes(x = Species, y = log2FC, fill = Species)) +
  geom_hline(yintercept=0, alpha=.8, linetype="dashed", linewidth=.6)+
  geom_boxplot(outlier.shape = NA) +
  geom_point(
    position = position_jitter(width = 0.1),
    alpha = 0.6,size=1)+
  scale_fill_manual(
    values=c(
      "Apis florea"="#FFBE1D",
      "Camponotus floridanus"="#D55E00",
      "Polistes fuscatus"="#009E73",
      "Harpegnathos saltator"="#CC79A7")) +
  theme_classic() +
  ylab("log2 Fold Change") +
  xlab("") + theme(legend.position="none") +
  theme(axis.text.x = element_text(angle = 45, hjust = 1))
#L subfamily
p2 <- ggplot(subset(DE, Subfamily =="L"),
             aes(x = Species, y = log2FC, fill = Species)) +
  geom_hline(yintercept=0, alpha=.8, linetype="dashed", linewidth=.6)+
  geom_boxplot(outlier.shape = NA) +
  geom_point(
    position = position_jitter(width = 0.1),
    alpha = 0.6,size=1)+
  scale_fill_manual(
    values=c(
      "Apis florea"="#FFBE1D",
      "Camponotus floridanus"="#D55E00",
      "Polistes fuscatus"="#009E73",
      "Harpegnathos saltator"="#CC79A7")) +
  theme_classic() +
  ylab("log2 Fold Change") +
  xlab("") + theme(legend.position="none") +
  theme(axis.text.x = element_text(angle = 45, hjust = 1))
combined_plot <- p1 + p2
#Supplementary figure 2b-C
pdf("OR_9exon_L_antennae_crossspecies.pdf", 
    width = 7.5, height = 4.11)
combined_plot
dev.off()

#P. fuscatus compared to other species, sex-biased expression:

#9-exon subfamily
DE_9exon <- subset(DE, Subfamily =="9-exon")
DE_9exon[DE_9exon$log2FC < 0, ]

#do wasps have more male-biased genes than others?
species_summary <- DE_9exon %>%
  filter(!is.na(log2FC), !is.na(Species)) %>%
  group_by(Species) %>%
  summarise(
    total_genes = n(),
    negative_genes = sum(log2FC < 0),
    positive_genes = sum(log2FC >= 0),
    proportion_negative = negative_genes / total_genes,
    .groups = "drop")

species_summary

fisher_results <- species_summary %>%
  rowwise() %>%
  mutate(fisher = list({
    a <- negative_genes
    b <- positive_genes
    c <- sum(species_summary$negative_genes) - a
    d <- sum(species_summary$positive_genes) - b
    mat <- matrix(
      c(a, b, c, d),
      nrow = 2,  byrow = TRUE)
    fisher.test(mat, alternative = "two.sided")   
  }),
  odds_ratio = unname(fisher$estimate),
  CI_lower = fisher$conf.int[1],
  CI_upper = fisher$conf.int[2],
  p_value = fisher$p.value) %>%
  ungroup() %>%
  select(-fisher) %>%
  mutate(p_adjusted = p.adjust(p_value, method = "BH"))

as.data.frame(fisher_results)

#L subfamily
#9-exon subfamily
DE_L <- subset(DE, Subfamily =="L")
DE_L[DE_L$log2FC < 0, ]

#do wasps have more male-biased genes than others?
species_summary <- DE_L %>%
  filter(!is.na(log2FC), !is.na(Species)) %>%
  group_by(Species) %>%
  summarise(
    total_genes = n(),
    negative_genes = sum(log2FC < 0),
    positive_genes = sum(log2FC >= 0),
    proportion_negative = negative_genes / total_genes,
    .groups = "drop")

species_summary

fisher_results <- species_summary %>%
  rowwise() %>%
  mutate(fisher = list({
    a <- negative_genes
    b <- positive_genes
    c <- sum(species_summary$negative_genes) - a
    d <- sum(species_summary$positive_genes) - b
    mat <- matrix(
      c(a, b, c, d),
      nrow = 2,  byrow = TRUE)
    fisher.test(mat, alternative = "two.sided")   
  }),
  odds_ratio = unname(fisher$estimate),
  CI_lower = fisher$conf.int[1],
  CI_upper = fisher$conf.int[2],
  p_value = fisher$p.value) %>%
  ungroup() %>%
  select(-fisher) %>%
  mutate(p_adjusted = p.adjust(p_value, method = "BH"))

as.data.frame(fisher_results)

#does overall log2FC differ across species?

wilcox_data <- DE_L %>%
  filter(!is.na(log2FC), !is.na(Species)) %>%
  mutate(
    group = ifelse(Species == "Polistes fuscatus",
                   "Polistes fuscatus", "Other species"))

wilcox.test(
  log2FC ~ group,
  data = wilcox_data,
  alternative = "two.sided",
  exact = FALSE)
```
