## Supplemental files and code for "A developmental transcriptomic atlas of a paper wasp reveals when, where, and in which sex odorant receptors are expressed": OR_tree_plotting.R

```
#Produce tree figures of Hymenopteran Odorant receptors. 


# Install/load required package
library(ggplot2)
library(ape)
library(ggtree)
library(dplyr)
library(stringr)

# Read tree files of Hymenoptera OR subfamilies
Lfamily <- read.tree("RAxML_bipartitions.20220501_Hym_L_subfamily_ORs_protein")
exon9family <- read.tree("RAxML_bipartitions.20220501_Hym_9exon_subfamily_ORs_protein")

#Read logFC DE values. All values contrast male and female for the respective species
DE <- read.csv("OR_L_9exon_differential_expression.csv")
#Remove Ooceraea, as it is not included in the trees
DE <- subset(DE, Species != "Ooceraea biroi")
DE_L <- subset(DE, Subfamily == "L")      
DE_9exon <- subset(DE, Subfamily == "9-exon")      

#Match names between tree and DE 
DE_9exon <- DE_9exon %>%
  mutate(Gene.id = if_else(
    Species == "Polistes fuscatus",
    paste0(Gene.id, "_9-exon"),
    Gene.id))

DE_L <- DE_L %>%
  mutate(Gene.id = if_else(
    Species == "Polistes fuscatus",
    paste0(Gene.id, "_L"),
    Gene.id))


## #9exon, 4 species, with logFC ring on exterior ----

# assign species to every tip
tip_species <- data.frame(
  label = exon9family$tip.label) %>%
  mutate(
    species = case_when(
      grepl("^Af", label) ~ "Apis florea",
      grepl("^Cf", label) ~ "Camponotus floridanus",
      grepl("^Pfus", label) ~ "Polistes fuscatus",
      grepl("^Hs", label) ~ "Harpegnathos saltator",
      TRUE ~ NA_character_))

# get species-pure clades
Ntip <- Ntip(exon9family)

get_desc_tips <- function(tree, node) {
  d <- phangorn::Descendants(tree, node, type="tips")[[1]]
  d
}

node_df <- lapply((Ntip+1):(Ntip+exon9family$Nnode), function(node){
  tips <- get_desc_tips(exon9family, node)
  spp <- unique(
    tip_species$species[match(
      exon9family$tip.label[tips],
      tip_species$label)])
  
  data.frame(node = node,
    species = if(length(spp)==1) spp else NA)
}) %>% bind_rows()

# tip nodes
p <- ggtree(exon9family)
tip_nodes <- p$data %>%
  filter(isTip) %>%
  select(node, label) %>%
  left_join(tip_species, by="label")

# combine tips + internal nodes
plot_data <- bind_rows(node_df, tip_nodes)
tree_genes <- exon9family$tip.label

ring_data <- data.frame(
  label = tree_genes) %>%
  left_join(DE_9exon %>%
      select(label = Gene.id, log2FC),  by = "label")

fc_mat <- ring_data %>%
  select(label, log2FC)

rownames(fc_mat) <- fc_mat$label
fc_mat$label <- NULL

fc_mat <- as.data.frame(fc_mat)

p <-   ggtree(exon9family,
         layout="circular") %<+% plot_data +
  geom_tree(aes(color=species),
    linewidth=0.4) +
    geom_tiplab(aes(color=species),
    align=TRUE,  linetype="dotted",  linesize=0.2,  size=0) +
  geom_tippoint(aes(color=species),
    size=0.6) +
  scale_color_manual(values=c(
      "Apis florea"="#FFBE1D",
      "Camponotus floridanus"="#D55E00",
      "Polistes fuscatus"="#009E73",
      "Harpegnathos saltator"="#CC79A7"),
    na.value="grey40", na.translate=FALSE) +
  theme(legend.position="right" )

gheatmap(p, fc_mat,
  offset = 0.02,  width = 0.14,
  colnames = FALSE) +
  scale_fill_gradient2(
    high = "#2166AC",
    mid = "white",
    low = "#B2182B",
    midpoint = 0,
    name = "log2FC",
    na.value = "grey90")

#

## Subfamily L, 4 species, with logFC ring on exterior ----

# assign species to every tip
tip_species <- data.frame(
  label = Lfamily$tip.label) %>%
  mutate(
    species = case_when(
      grepl("^Af", label) ~ "Apis florea",
      grepl("^Cf", label) ~ "Camponotus floridanus",
      grepl("^Pfus", label) ~ "Polistes fuscatus",
      grepl("^Hs", label) ~ "Harpegnathos saltator",
      TRUE ~ NA_character_))

# get species-pure clades
Ntip <- Ntip(Lfamily)

get_desc_tips <- function(tree, node) {
  d <- phangorn::Descendants(tree, node, type="tips")[[1]]
  d
}

node_df <- lapply((Ntip+1):(Ntip+Lfamily$Nnode), function(node){
  tips <- get_desc_tips(Lfamily, node)
  
  spp <- unique(
    tip_species$species[match(
      Lfamily$tip.label[tips],
      tip_species$label)])
  
  data.frame(node = node,
    species = if(length(spp)==1) spp else NA)
}) %>% bind_rows()

# tip nodes
p <- ggtree(Lfamily)
tip_nodes <- p$data %>%
  filter(isTip) %>%
  select(node, label) %>%
  left_join(tip_species, by="label")

# combine tips + internal nodes
plot_data <- bind_rows(node_df, tip_nodes)

tree_genes <- Lfamily$tip.label

ring_data <- data.frame(
  label = tree_genes) %>%
  left_join(DE_L %>%
      select(label = Gene.id, log2FC),  by = "label")

fc_mat <- ring_data %>%
  select(label, log2FC)

rownames(fc_mat) <- fc_mat$label
fc_mat$label <- NULL

fc_mat <- as.data.frame(fc_mat)

p <-   ggtree(Lfamily,
              layout="circular") %<+% plot_data +
  geom_tree(aes(color=species),  linewidth=0.4) +
  
  geom_tiplab(aes(color=species),
    align=TRUE,  linetype="dotted",  linesize=0.2,  size=0) +
  geom_tippoint(aes(color=species),
    size=0.6) +
  
  scale_color_manual(values=c(
      "Apis florea"="#FFBE1D",
      "Camponotus floridanus"="#D55E00",
      "Polistes fuscatus"="#009E73",
      "Harpegnathos saltator"="#CC79A7"),
    na.value="grey40", na.translate=FALSE) +
  theme(legend.position="right" )

gheatmap(p, fc_mat,
  offset = 0.02,  width = 0.14,
  colnames = FALSE) +
  scale_fill_gradient2(
    high = "#2166AC",
    mid = "white",
    low = "#B2182B",
    midpoint = 0,
    name = "log2FC",
    na.value = "grey90")
```
