## Supplemental files and code for "A developmental transcriptomic atlas of a paper wasp reveals when, where, and in which sex odorant receptors are expressed": README.txt

### Start README

### Data and Scripts from: A developmental transcriptomic atlas of a paper wasp reveals when, where, and in which sex odorant receptors are expressed.

Authors: Ronald D. Brown†, Colby B. Behrens†, Andrew W. Legan, Michael J Sheehan*

Laboratory for Animal Social Evolution and Recognition 
Department of Neurobiology and Behavior
Cornell University
Ithaca NY, 14853

†equal contribution
*email for correspondence: msheehan@cornell.edu (ORCID:0000-0002-3949-7873)


* README contents:
-Associated manuscript
-Study summary
-Software information
-Dataset contents
--------


## Associated manuscript:
*Title: A developmental transcriptomic atlas of a paper wasp reveals when, where, and in which sex odorant receptors are expressed
*Authors: as above

##Study summary:
This dataset includes data from a bulk RNAseq study of Polistes fuscatus paper wasp development. Samples were collected across wasp development, spanning the first larval instar through adult males and females. As individuals developed, samples were also increasingly split into distinct tissues (head, body, antennae, thorax, abdomen). The raw counts, normalized counts, and other files associated with the manuscript's analyses are included here. See associated manuscript for more information.

## Software information:
The software R is required to run the analyses performed here. R version 4.5.0 was used in these analyses. The following R packages may be required in throughout the analyses: ggplot2, dplyr, DESeq1, scales, pheatmap, grid, patchwork, stringr, lmtest, ape, ggtree

## Data and File Overview:
The dataset includes 9 data files in .csv format, 2 tab-delimited files, 2 tree files, and 3 R scripts required for anaysis and visualization. Transcript counts and their resulting outputs are new to this study, but note that some analyses call data from a previously published dataset (Legan et al. 2021 "Expansion and Accelerated Evolution of 9-Exon Odorant Receptors in Polistes Paper Wasps". Molecular Biology & Evolution 38(9)).

-File 1: htseq_count_matrix_processed.tsv - This file includes the raw counts of bulk RNAseq samples derived from htseq. 

-File 2: Metadata_processed.csv - This file includes sample metadata associated with the RNA transcript counts. Variables described below.
	*Sample_ID: name of the RNA sample	
	*Stage: Developmental stage of the sample
	*Tissue: Tissue sampled from the sample
	*Sex: Sex of the sample
	*GrossStage: Overall stage (Larva, Prepupae, Pupa, Adult) of the sample
	*VoidState: Overall stage relating to shedding the myconium (BeforeVoid or AfterVoid).
	*Stage_Tissue: Stage and tissue variables combined

-File 3: normalized_counts.csv - Transcript counts that have been normalized through DEseq2. This file is appropriate to use immediately with the Single_gene_development_plotting.R script. 

-File 4: stage_tissue_enrichment.csv - Results of an enrichment test. For each stage/tissue, whole-transcriptome genes were examined for enriched expression.  Uncharacterized genes were then tested for over-representation within enriched gene sets. Enriched genes must have a log2(cpm+1) expression in the group that 2 units higher than the average expression across all other groups & must have mean expression of at least 5CPM. Variables described below. 
	*cat - category of genes being tested. Here, all are "uncharacterized"
	*group - Stage and tissue being examined
	*stage - developmental stage being examined
	*n_enriched - number of enriched genes
	*n_cat - number of enriched genes belonging to the "uncharacterized" gene class
	*frac_cat - fraction of enriched genes belonging to the "uncharacterized" gene class	
	*OR - Odds ratio testing if the group is over or under represented among enriched genes	
	*lo - lower bound of OR (95% confidence interval)
	*hi - upper bound of OR (95% confidence interval)
	*p - p value, fisher's exact test
	*p_BH - Benjamini-Hochberg corrected p values

-File 5: group_OR_Orco.csv - summed odorant receptor and Orco expression across each group, with comparisons to OR capacity estimated from antennal expression. Variables described below. 
	*Stage_Tissue - Stage and tissue examined
	*sum_OR_CPM - summed CPM expression of all OR genes (excluding Orco)
	*Orco_CPM - expression of Orco gene
	*sumOR_per_Orco	- summed OR expression divided by Orco expression
	*fold_vs_antenna - OR/Orco expression compared to antenna
	*OR_capacity_from_Orco - Estimated usable OR expression according to Orco expression, based on patterns in antennal samples
	*min_share_OR_beyond_Orco - Minimum OR expression that can't be accounted for by Orco, using antenna as the base estimate. Caluclation is 1-1/fold_vs_antenna

-File 6: gene_class_tau.csv - Tau, a measure of tissue specificity, was calculated across the entire sampling dataset and across all genes. Variables described below. 
	*GeneID - Name of the P. fuscatus gene
	*cat - category of gene (annotated, uncharacterized, ...)
	*plen - protein length of the gene
	*span - span of the gene annotation
	*name - NCBI annotatin name of the gene
	*tau - whole-dataset tau, a measure of tissue/stage specificity
	*maxcpm - maximum counts per million of the gene across the entire dataset
	*maxgroup - stage and tissue with the maximum counts per million of the gene

-File 7: Polistes_OR_metadata - File from Legan et al. 2021 describing each odorant receptor in the Polistes annotation. 

-File 8: or_specificity_evolution_arrays.csv - Expression, tissue specificity, and molecular evolutionary rates of each P. fuscatus OR gene. Variables described below.
	*OR - Name of the OR gene
	*subfamily - OR gene subfamily
	*subfamily_size_in_genome - Number of OR genes belonging to the family in Polistes fuscatus
	*OR_length_aa - amino acid length of the OR gene
	*antennae_CPM - CPM of the gene detected in antennae	
	*adult_head_CPM	- CPM of the gene detected in adult head samples
	*larval_groups_detected	- Names of larval tissues/stages with detectable expression of the gene
	*n_larval - Number of larval tissues/stages with detectable expression of the gene	
	*max_larval_CPM	- Maximum counts per million expression from a larval group
	*prepupal_groups_detected - Names of prepupal tissues/stages with detectable expression of the gene	
	*nonantennal_groups_detected - Names of nonantennal tissues/stages with detectable expression of the gene. Note that this excludes any sample with "head" tissue. 
	*max_nonantennal_CPM - Maximum counts per million expression of tissues excluding head and antennal samples
	*groups_detected_outside_antennae - Number of samples with detectable expression of the gene, other than antennae
	*OR_name - Annotated OR name
	*RBH_dominula - Reciprocal best blast hit of the OR gene from the Polistes dominula genome
	*ident_dominula	- Percent identity against P. dominula gene
	*tau_nonhead - tau, a measure of tissue specificity, calculated only among the nonhead (and non-antennal) tissues. 
	*nine_exon - True/False if the gene is in the 9-exon family
	*log_antCPM - log transformed CPM of antennal expression of the OR gene
	*orthogroup - Orthogroup of the OR gene
	*og_subfamily - Subfamily of the OR gene
	*omega	- omega values of P. fuscatus vs P. dorsalis from Legan et al. 2021
	*kappa	- kappa values of P. fuscatus vs P. dorsalis from Legan et al. 2021
	*array_id - Unique identifier of the array including the OR gene
	*array_size - Number of OR genes in the array
	*n_intact_in_array- Number of intact OR genes in the array
	*dN_dom	- Nonsynonymous molecular evolution, P. fuscatus vs P. dominula
	*dS_dom - Synonymous molecular evolution, P. fuscatus vs P. dominula	
	*w_dom - Synonymous/Nonsynonymous molecular evolution, P. fuscatus vs P. dominula

-File 9: Wasp_receptors_ncbi.csv - Short list of annotated receptors belonging to gustatory, ionotropic, and photoreceptor families.

-File 10: OR_L_9exon_differential_expression.csv - Male vs female differential expression values from 5 Hymenopteran species (Polistes fuscatus, Ooceraea biroi, Harpegnathos saltator,Camponotus floridanus, Apis florea). LogFC values indicate female bias (positive) or male bias (negative). Variables described below.
	*Species: Species data is derived from
	*Gene id: Name of the odorant receptor gene being examined
	*Subfamily: Odorant receptor subfamily
	*log2FC: log2 transformed fold change of female vs male expression. Positive values indicate female bias, negative values indicate male bias. 
	*Source: Publication source of the data 

-File 11: ncbi_genes.tsv - NCBI gene annotations of Polistes fuscatus, default download 

-File 12: RAxML_bipartitions.20220501_Hym_9exon_subfamily_ORs_protein - Tree file for OR "9-exon" subfamily protein sequences across four Hymenopteran species. 

-File 13: RAxML_bipartitions.20220501_Hym_L_subfamily_ORs_protein - Tree file for OR "L" subfamily protein sequences across four Hymenopteran species.

-Script 1: Developmental_transcriptome_analysis.R - Primary analysis script for the manuscript. Raw transcript counts are normalized and DE is estimated via DESeq2. Additional analysis and visualizations of expression specificity, expression dynamics, and molecular rate of evolution are included. 

-Script 2: Single_gene_developmental_plotting.R - Resource to plot the expression dynamics of any Polistes fuscatus gene across development and tissues. User needs to supply the NCBI name (LOC#########) to plot expression.

-Script 3: OR_tree_plotting.R - Plots gene trees of "9-exon" and "L" OR subfamilies across 4 Hymenopteran species. Sex-biased differential expression is plotted as a ring around the exterior of the trees to display male- and female-biased expression.
