## Supplemental files and code for "A developmental transcriptomic atlas of a paper wasp reveals when, where, and in which sex odorant receptors are expressed": Single_gene_developmental_plotting.R

```
#Plot the expression patterns of specific genes across tissues of Polistes fuscatus development

#Load libraries
library(ggplot2)
library(dplyr)

#Plotting variables
Tissue_order <-c("Antennae","Head","Thorax","Abdomen","Body","Whole")
Tissue_color <- c("Antennae"="#640015","Head"="#B10026","Thorax"="#FC4E2A",
                  "Abdomen"="#FD8D3C","Body"="#FEB24C","Whole"="#FDDD87")
Stage_order<-c("L1","L3","L5","PreVoid","PostVoid","P1","P3","P5","Adult")


#Load normalized counts of the developmental transcriptome
norm_counts <- as.matrix(read.csv("normalized_counts.csv",row.names = "X"))

#sample metadata
meta <- read.csv("Metadata_processed.csv")
row.names(meta)=meta$Sample_ID


#Function to make a plot according to a gene name
plot_gene_expression <- function(gene,custom_name) {
  # Get expression values
  expr <- log2(norm_counts[gene, ] + 1)
  plot_df <- meta
  plot_df$Expression <- expr[rownames(plot_df)]
  plot_df$Stage <- factor(
    plot_df$Stage,
    levels = Stage_order)
  plot_df_sum <- plot_df %>%
    group_by(Stage, Tissue) %>%
    summarise(Mean = mean(Expression), SD = sd(Expression),
              N = n(),SE = SD / sqrt(N), .groups = "drop")
  
  plot_df_sum$Tissue <- factor(
    plot_df_sum$Tissue, levels = Tissue_order)
  #These edges help keep a consistent line across stages/tissues
  edges <- data.frame(
    Stage1 = c(
      "L1","L1", "L3","L5","PreVoid","PostVoid","P1","P3","P5",
      "L3","L5","PreVoid","PostVoid","P1","P3","P5","P5",
      "P3","P5"),
    Tissue1 = c(
      "Whole","Whole", "Body","Body","Body","Body","Thorax","Thorax","Thorax",
      "Head","Head","Head","Head","Head","Head","Head","Head",
      "Abdomen","Abdomen"),
    Stage2 = c(
      "L3","L3", "L5","PreVoid","PostVoid","P1","P3","P5","Adult",
      "L5","PreVoid","PostVoid","P1","P3","P5","Adult","Adult",
      "P5","Adult"),
    Tissue2 = c(
      "Body","Head", "Body","Body","Body","Thorax","Thorax","Thorax","Thorax",
      "Head","Head","Head","Head","Head","Head","Head","Antennae",
      "Abdomen","Abdomen"))
  
  edge_df <- edges %>%
    left_join(plot_df_sum,
              by = c("Stage1" = "Stage",
                     "Tissue1" = "Tissue")) %>%
    rename( x1 = Stage1,y1 = Mean) %>%
    left_join(plot_df_sum,
              by = c("Stage2" = "Stage","Tissue2" = "Tissue")) %>%
    rename(x2 = Stage2,y2 = Mean)
  ggplot() +
    geom_segment(data = edge_df,
                 aes(x = x1,y = y1,xend = x2,yend = y2,
                     color = Tissue1),linewidth = 1) +
    geom_errorbar(data = plot_df_sum,
                  aes(x = Stage,ymin = Mean - SE,
                      ymax = Mean + SE, color = Tissue),
                  width = 0.15) +
    geom_point(data = plot_df_sum,
               aes(x = Stage,y = Mean, color = Tissue),
               size = 3) +
    #remove the legend if desired:
    scale_color_manual(name = "Tissue",values = Tissue_color) +
    labs(title = paste0(gene,"\n",custom_name),x = "Stage",y = "log2(normalized counts + 1)") +
    theme_classic()+
    theme(plot.title = element_text(face = "bold"))+
    theme(legend.position="none")
}

#type gene ID in first position, which is used for plotting
#second position can hold common name, which must be manually added/changed, or left blank
#plot_gene_expression("","")

#Examples:
#Vitellogenin
plot_gene_expression("gene-LOC122522259","Vitellogenin")
#Ecdysone receptor
plot_gene_expression("gene-LOC122519931","Ecdysone Receptor")
#JHAMT
plot_gene_expression("gene-LOC122522486","JHAMT")
#Orco
plot_gene_expression("gene-PfusOrco","Orco")
```
